# Integrating Transcriptomic and Morphological Profiling for Developmental Toxicity Assessment in 3D Stem Cell-Derived Embryoid Bodies

**DOI:** 10.64898/2026.12.26.776419

**Authors:** Brian Bwanya, Barry Jutten, Timo Rademakers, Stefan Giselbrecht, Florian Caiment, Pinak Samal

## Abstract

Current *in vitro* developmental toxicity screening in 3D microtissues relies predominantly on morphological imaging, which can miss complex, sub-phenotypic molecular disruptions. To bridge this gap, we integrated high-throughput imaging with matched bulk RNA sequencing to profile compound-induced effects on embryoid bodies (EBs) derived from mouse embryonic stem cells (mESCs). EBs were exposed to 15 reference compounds curated from established developmental toxicity studies across three dose levels, ranging from 0.4 nM to 850 mM. Cytotoxic transcriptional stress was captured via a composite Cytotoxicity Index (CI), defined as the mean scaled enrichment score across four pathways, namely apoptosis, ferroptosis, macroautophagy, and anoikis, and served as a transcriptomic surrogate for molecular stress engagement. Empirical Points-of-Departure (PoDs) were derived from both the CI (tPoD) and a seven-feature morphological distance (mPoD). Morphology only partially distinguished transcriptionally cytotoxic from non-cytotoxic conditions, with shrinkage-associated features negatively correlated with the CI. Morphological profiling yielded an mPoD for 14 of 15 compounds, whereas transcriptomics yielded a tPoD for 9 of 15. No statistically significant agreement was observed on whether the compounds exhibited unidirectional dose-response trends (Spearman ρ = −0.36, *P* = 0.19). Translational benchmarking against published *in vivo* teratogenicity outcomes yielded area under the receiver operating characteristic curve (AUC-ROC) values of 0.71 for the tPoD and 0.65 for the mPoD, both achieving perfect specificity among the compounds with a finite PoD. PoDs from both readouts generally fell below maternal Cmax. The integrated framework establishes imaging-based morphology analysis and transcriptomics as complementary readouts whose joint use sharpens *in vitro* developmental toxicity screening.

## 1. Introduction

Cellular model systems provide defined experimental environments for investigating development, disease mechanisms, and chemical responses. Three-dimensional (3D) microtissue cultures and stem cell-derived aggregates provide a multicellular environment that more closely approximates native structural and signaling complexity (Samal et al., 2019). These 3D systems enable recreation of physiologically relevant biological processes such as cell differentiation and tissue patterning that regulate transcriptional programs and metabolic states (Hofer & Lutolf, 2021; Yin et al., 2016). Their structural fidelity positions them as scalable platforms for assessment of compound toxicity (Warkus & Marikawa, 2017; Yuan & Marikawa, 2017). Stem cell-derived 3D cell culture systems that quantify embryoid body (EB) growth and morphometric features have demonstrated strong predictive value for screening therapeutic drugs and environmental compounds for developmental toxicity (Warkus & Marikawa, 2017; Yuan & Marikawa, 2017).

Chemical exposure of 3D cell aggregates can elicit multiscale responses ranging from early transcriptional reprogramming and metabolic recalibration to higher-order architectural remodeling (Mantziou et al., 2021; Spinu et al., 2020; Viant et al., 2019). Resolving such responses requires multimodal analysis capable of capturing both the molecular and structural dimensions. Transcriptomic profiling addresses the molecular dimension by enabling systematic quantification of pathway activation underlying chemical response (Krewski et al., 2020; Sutherland et al., 2018). Such pathway-level analysis captures coordinated shifts in systems state that reflect network reorganization rather than isolated gene changes (Norman et al., 2019). As these molecular programs unfold, they lead to changes in cytoskeletal organization, cell-cell adhesion, and extracellular matrix (ECM) dynamics, resulting in structural remodeling (Putra et al., 2023; Wu et al., 2023).

While transcriptomics defines the molecular dimension of chemical response, complementary approaches are required to quantify changes in aggregate morphology in a scalable manner. High-throughput imaging addresses this gap by quantifying multidimensional morphological features encompassing size, shape, texture, and cell organization (Chandrasekaran et al., 2021; Haghighi et al., 2022; Lukonin et al., 2021; Schneidewind et al., 2020; Tang et al., 2024; Way et al., 2022). These morphological descriptors can be systematically derived from microscopy images using automated image analysis platforms such as CellProfiler (Stirling et al., 2021).

Despite advances in both transcriptomic and morphological profiling, the quantitative relationship between gene expression profiles and structural phenotypes remains insufficiently defined during drug screening. Gene expression and cell morphology each capture distinct yet complementary aspects of biological response (Bao et al., 2022; Kueckelhaus et al., 2024; Zhang et al., 2025). Cross-modal integration of omics and imaging data has increasingly gained attention in drug discovery and phenotypic screening (Pruteanu & Bender, 2023; Tang et al., 2024), and multiscale transcriptomic mapping has been demonstrated for selected compound classes (Hansen et al., 2024). However, systematic frameworks for quantitatively linking transcriptional states to morphology of 3D cell aggregates, particularly across a panel of diverse compounds and multiple dose levels, remain underdeveloped (Piergiovanni et al., 2025).

This unresolved relationship was investigated through an integrated multiscale framework linking transcriptional pathway activation to morphological remodeling in 3D mouse embryonic stem cell (mESC)-derived embryoid bodies (EBs). A chemically diverse panel of 15 compounds was profiled across three dose levels using matched RNA sequencing and imaging-based quantitative morphology analysis. Cytotoxic stress was quantified via a composite Cytotoxicity Index (CI), derived from single-sample gene set enrichment of four established cellular stress programs: apoptosis, ferroptosis, macroautophagy, and anoikis. These mechanisms were selected to capture a comprehensive spectrum of regulated cell death, spanning classical caspase cascades, lipid peroxidation, stress-responsive degradation, and detachment-induced death highly relevant to 3D microtissues (Adeshakin et al., 2021; Galluzzi et al., 2018; Jiang et al., 2021; Mizushima & Levine, 2020). Image-derived features of aggregate morphology encompassing shape, shrinkage, compactness, and spatial organization were subsequently evaluated for their associations with the CI-derived transcriptional stress score. Ultimately, this framework investigates whether the integration of transcriptomic profiling with image-derived morphological readouts enhances the resolution of *in vitro* developmental toxicity screening.

## 2. Methods

### 2.1. Cell culture and microfabrication of microwell arrays

H2B-RFP mESCs were cultured as described in detail by Vrij et al. (2022). Briefly, the cells were cultured on 0.1% w/v gelatin-coated tissue culture-treated polystyrene dishes. The cells were cultured in 2i/LIF (i.e, in presence of 1 μM PD0325901, 3 μM CHIR99021 and 10 ng/mL Leukemia Inhibitory Factor) conditions in advanced N2B27 as described earlier (Vrij et al., 2022). mESCs were cultured for at least two passages before forming embryoid bodies (EBs). The EB induction medium consisted of advanced N2B27 with 10 nM Retinoic Acid, 3 µM CHIR99021, 50-100 ng/mL FGF4, 1 mM 8Br-cAMP and 50 µM 2-mercaptoethanol. For formation of EBs, PDMS stamps were used to generate agarose microwell arrays (Vrij et al., 2016). Each well of the 96-well plate consisted of 430 microwells of 200 µm diameter fabricated using 2.2% agarose (in PBS).

### 2.2. Compound exposure and high-throughput imaging of microwells

A high-throughput imaging pipeline was set up to evaluate the developmental effects of fifteen reference compounds on EBs. These EBs have been previously shown to encompass both epiblast and primitive endoderm lineages mimicking early mouse embryonic development (Vrij et al., 2019; Vrij et al., 2022). The compound panel was derived from established developmental toxicity studies and covered both teratogenic and non-teratogenic exposures (Daston et al., 2014; Ich, 2020; Mantziou et al., 2021). The evaluated panel consisted of: Retinoic Acid, Valproic Acid, Bosentan, Phenytoin, Ibuprofen, Penicillin G, Methanol, Caffeine, Hydroxyurea, Ethylene glycol, Propylene Glycol, Ramelteon, Glycolic Acid, Butylparaben and MEHP. Each compound was tested at low, medium and high concentrations (Supplementary Table 1), selected from maternal Cmax values (Daston et al., 2014) and concentrations previously tested in 3D gastruloids (Mantziou et al., 2021). Controls comprised untreated EBs and EBs exposed to vehicle (water or DMSO). The DMSO concentrations, 1.25 µL/mL (DMSO1) and 0.73 µL/mL (DMSO2), matched the highest and second-highest vehicle concentrations in treated samples. From 48 to 120 hours post-seeding (hps), the medium was refreshed daily with advanced N2B27 containing the respective compound. At 120 hps, EBs from each condition were either fixed for imaging or harvested from the microwells for RNA sequencing.

For high-throughput imaging, the EBs were fixed within the microwells using 4% paraformaldehyde for 45 minutes followed by three washes with PBS. The samples were permeabilized with 0.25% Triton X-100 (in BlockAid blocking solution) for 2 hours, followed by staining with Phalloidin 488 (1:500) and Hoechst (1:1000) for 2 hours (both in BlockAid blocking solution). After incubation, the wells were washed with PBS (5 times) and stored in PBS at 4°C until further imaging. Subsequently, high-throughput imaging was performed using a Nikon eclipse Ti-S microscope using the Nikon NIS Elements stitching function.

### 2.3. Total RNA Extraction and Library Preparation

EBs harvested at 120 hps were collected in cold PBS, pelleted by centrifugation and homogenized in QIAzol Lysis Reagent. Total RNA was isolated using the miRNeasy Micro Kit (Qiagen GmbH, Hilden, Germany) according to the manufacturer’s instructions. Poly(A)-selected libraries were prepared from 1 µg of total RNA per sample using the NEXTFLEX Rapid Directional RNA-Seq Kit 2.0 (NOVA-5198-02, PerkinElmer) and NEXTFLEX Poly(A) Beads 2.0 (NOVA-512992, PerkinElmer). Library preparation was automated on a Zephyr G3 NGS liquid handling system. Samples were multiplexed using NEXTFLEX Unique Dual Index Barcodes (NOVA-512923, PerkinElmer), and libraries were amplified for 10 PCR cycles.

### 2.4. Morphological feature processing

Cell morphology features were extracted using CellProfiler (Stirling et al., 2021). In total, 112 features were extracted for each EB. Out of these, non-informative identifier columns and features containing missing values were removed. Feature names were standardized for consistency. For each compound–dose condition, numeric features were summarized using the median across objects to reduce sensitivity to outliers. Following aggregation, 49 compound–dose conditions were retained for downstream analysis, matching the transcriptomic dataset. All morphological features were z-score standardized across conditions prior to multivariate analysis. Principal component analysis (PCA) was performed on the standardized feature matrix to assess global morphological separation across compounds and doses.

### 2.5. Data Pre-processing and Quantification

Raw sequencing reads underwent adapter trimming and quality control processing utilizing fastp (Chen et al., 2018) (v0.23.2). The trimmed reads were then quantified using Salmon (Patro et al., 2017) (v1.9.0) against the primary assembly of the mouse reference genome GRCm39 (Ensembl release 104, version M27). Following quantification, raw transcript counts were merged at the gene level. Two-dimensional (2D) monolayer samples (n = 3) were excluded from downstream analyses to maintain focus on 3D microtissues, which provided both transcriptomic and morphological data. Genes with counts per million (CPM) greater than 1 in at least 75% of samples were retained to ensure robust expression coverage. Replicate consistency was evaluated using pairwise Pearson correlations within each compound-dose group. Samples exhibiting substantially lower within-condition correlation (mean *r* < 0.8) were flagged as potential technical outliers and excluded prior to normalization. After quality control, 137 of 141 RNA-seq samples were retained, representing 49 conditions (45 compound–concentration combinations and four control groups). Count data were normalized using DESeq2 (Love et al., 2014) via size-factor estimation, followed by variance stabilizing transformation (VST) to reduce mean-variance dependency. Principal component analysis (Supplementary Figure 1d) of the VST-transformed expression data confirmed appropriate clustering of biological replicates and dose-dependent structure.

### 2.6. Calculation of transcriptomic cytotoxicity index

Mouse-specific gene sets were retrieved from the Molecular Signatures Database (MSigDB) using the msigdbr R package version 25.1.1 (Castanza et al., 2023; Dolgalev, 2025). Only the Hallmark (MH) (Carlson, 2025), Canonical Pathways (M2) (Fabregat et al., 2018; Kanehisa et al., 2021), and Gene Ontology Biological Process (M5) (Gene Ontology Consortium, 2021) collections were queried. To capture mechanistically diverse stress responses in 3D microtissues, four distinct pathways were selected: apoptosis (caspase-mediated cell-death signalling), ferroptosis (iron-dependent lipid peroxidation), macroautophagy (autophagic stress responses), and anoikis (detachment-associated apoptotic signalling) (Ashrafizadeh et al., 2019; Yuan & Ofengeim, 2024). This panel was chosen to provide broad, representative coverage of molecular stress responses relevant to EB culture rather than an exhaustive representation of cell-death mechanisms. Ensembl identifiers were mapped to gene symbols using the org.Mm.eg.db annotation database version 3.21.0 (Carlson, 2025), and duplicate mappings were removed to ensure one-to-one correspondence. Variance-stabilized expression data were analyzed with single-sample Gene Set Variation Analysis (GSVA) (Hanzelmann et al., 2013) using the ssgseaParam function to compute enrichment scores per pathway per sample. The resulting single sample Gene Set Enrichment (ssGSEA) scores were z-score scaled across samples for each pathway to enable cross-pathway comparability. The CI for each sample was defined as the mean scaled enrichment across the four selected pathways, representing the aggregate transcriptional enrichment of stress- and cell-death–associated programmes. The CI is therefore an integrated transcriptomic stress score across the four cell-death associated pathways, not a single-gene readout or a direct or absolute measurement of cell viability. It quantifies overall transcriptional engagement rather than the directionality of pathway activation or inhibition. Replicate-level CI values were averaged per compound–dose condition for integration with morphological data. Cytotoxic stress was defined as CI exceeding the mean plus two standard deviations of the untreated control replicates. Conditions above this threshold were classified as transcriptionally cytotoxic, and all others as non-cytotoxic. The code used to generate these results is available at https://github.com/TGX-UM/CellPainting/blob/main/CellPainting.R

### 2.7. Integration of transcriptomic and morphological data

Compound and dose annotations were harmonized across RNA-seq and image-derived datasets prior to integration. Datasets were merged using an inner join on compound and dose identifiers, ensuring one-to-one correspondence between transcriptomic CI values and aggregated morphological feature profiles for each treatment condition. To quantify associations between morphological phenotypes and transcriptional cytotoxicity, Pearson correlation coefficients were computed between each numeric morphological feature and the CI across conditions. Features were ranked according to the absolute magnitude of correlation to identify morphological parameters most strongly associated with transcriptional stress responses. Subsequent analyses were narrowed to a curated subset of seven biologically interpretable morphological features representing complementary structural domains: shrinkage-associated metrics (MeanRadius and Area), shape descriptors (Zernike_2_2 and Eccentricity), compactness (FormFactor), and higher-order spatial descriptors (Zernike_6_0 and Zernike_8_0). These features were selected based on their interpretability and consistent associations with cytotoxic-stress signatures, enabling exploratory assessment of relationships between cell-death-associated transcriptional enrichment and quantifiable alterations in microtissue morphology.

### 2.8. Dose–response analysis and empirical points-of-departure

Per compound transcriptional and morphological potency was estimated using an empirical Point-of-Departure (PoD) framework adapted for the three-dose study design (Page-Lariviere et al., 2019; Reardon et al., 2023). The four control groups (untreated, water, DMSO1 and DMSO2) provided the zero-concentration reference for each compound. The transcriptional response was the replicate-level CI. The morphological response was the Euclidean distance of each condition from the centroid of the four control conditions, computed on the seven selected z-scored features. The benchmark response (BMR) for each modality was defined as the mean control response plus one standard deviation, computed separately for the CI and the morphological distance. This BMR follows recommended practice for continuous endpoints of unknown adverse magnitude (NTP, 2018). BMR marks the onset of departure from baseline and is distinct from the two-standard-deviation threshold used to classify cytotoxic conditions. For each compound, the empirical PoD was the lowest tested concentration whose mean response exceeded the BMR, without interpolation or model fitting. The resulting transcriptional PoD (tPoD) and morphological PoD (mPoD) are inferred as screening-level thresholds, not modeled benchmark doses. Compounds whose response did not cross the BMR within the tested range were recorded as undetected by that modality. The tPoD and mPoD were compared along two axes. Modal detection was first cross-tabulated to count compounds detected by both modalities. Per-compound dose-monotonicity was then quantified as the Spearman rank correlation between concentration and response, computed separately for the transcriptional and morphological response. Concordance across modalities was reported as the Spearman correlation between the two per-compound ρ vectors.

### 2.9. Translational benchmarking against *in vivo* developmental toxicity

*In vivo* developmental toxicity outcomes for the 15 compounds were compiled from the published exposure-based validation list (Daston et al., 2014), supplemented by FDA pharmacology reviews and ECHA REACH dossiers for compounds outside the original Daston panel. Each compound was assigned a binary class as a developmental toxicant or non-toxicant. For nine compounds appearing in the positive-effects table of the Daston list, the maternal Cmax (the maximum systemic plasma concentration achieved at the documented effect level) served as the *in vivo* continuous benchmark. The empirical tPoD and mPoD per compound were tested as *in vitro* predictors of the *in vivo* class. Receiver operating characteristic (ROC) curves were generated separately for each readout using the negative log10 PoD as the discriminant score. Compounds without a finite PoD for a given readout were excluded from that readout’s ROC, threshold and Cmax concordance analyses. The ROC and threshold analyses therefore included 9 compounds for the tPoD and 14 for the mPoD. The paired DeLong test was restricted to the 8 compounds with finite PoDs in both readouts. The area under the ROC curve (AUC) was computed with the pROC (Robin et al., 2011) R package (version 1.19.0.1), and the difference between the tPoD and mPoD AUCs was tested with the DeLong method (DeLong et al., 1988). Threshold sweeping across log10 PoD percentiles identified the optimum balanced accuracy, with sensitivity, specificity and Matthews correlation coefficient (MCC) reported at the same threshold. Continuous concordance between *in vitro* PoD and Daston positive Cmax was quantified by Pearson and Spearman correlations on log10-transformed values. Compounds without a Daston positive Cmax were excluded from continuous concordance but retained for binary classification under their FDA or ECHA-assigned class.

## 3. Results

This study assessed transcriptomic measures of cytotoxic stress with matched image-derived EB morphology data. Transcriptomic profiles were characterized first to establish the molecular reference against which morphological phenotypes were subsequently evaluated. This analysis produced a pathway-derived CI summarizing the relative enrichment of cell stress and cell death-associated transcriptional programmes across compounds and doses. Morphological responses were then examined, and the predictive value of both modalities was benchmarked against *in vivo* teratogenic outcomes. The results presented below follow this sequence, moving from transcriptional stress responses to morphology and integrated dose-response analysis.

### 3.1. Transcriptomic cytotoxic stress responses vary across compounds and doses

Application of the CPM filter retained 12,243 genes for downstream analysis, ensuring robust and consistent expression coverage across treatment conditions (Supplementary Figure 1a). Replicate consistency was evaluated using pairwise Pearson correlations within each compound-dose group. One replicate each from Propylene Glycol (High), Valproic Acid (Mid), Bosentan (High), and Ibuprofen (Mid) exhibited reduced within-condition correlation (r < 0.8) and was excluded from subsequent analyses (Supplementary Figures 1c). Following VST transformation, PCA revealed structured transcriptional variation across treatments. The first principal component explained 22% of total variance (Supplementary Figure 1d).

Having established overall data quality and transcriptional structure, pathway-level cytotoxic stress was then examined across apoptosis, ferroptosis, macroautophagy, and anoikis. A total of 685 unique genes (715 pathway–gene entries across the four gene sets) were retrieved from MSigDB. Of these, 27 were shared by two or more pathways, whereas 658 were pathway-specific. The distribution of genes across pathways and their overlap are detailed in Supplementary Figures 2a and 2b. Hierarchical clustering of z-score–scaled ssGSEA scores revealed structured patterns of cell-death- and stress-associated transcriptional enrichment across compound-dose conditions (Figure 1a). The four pathways segregated into two principal clusters, with apoptosis grouping with macroautophagy, and anoikis grouping with ferroptosis, indicating coordinated transcriptional behavior within these pairs. Hydroxyurea at high dose exhibited the strongest overall transcriptional stress signature, with pronounced enrichment of ferroptosis-, anoikis-, and apoptosis-associated gene sets and moderate enrichment of the macroautophagy-associated gene set. Unexpectedly, low-dose phenytoin showed greater enrichment of the apoptosis-associated gene set than the mid and high doses, which displayed comparatively reduced apoptotic enrichment. Consistent with this observation, examination of the 20 most variable apoptosis-associated genes demonstrated higher expression at low dose phenytoin relative to mid and high doses of phenytoin (Supplementary Figure 6). Exceptions included *Hspb1, Ifitm3*, *Irf1* and *Timp1* genes which showed comparatively lower expression at the low dose. All phenytoin doses exhibited moderate enrichment of the ferroptosis-associated gene set. Solvent control conditions (DMSO2 and water) clustered together and displayed uniformly low relative enrichment scores across all four pathways. The untreated control condition similarly showed low pathway-enrichment scores, supporting the specificity of activation of transcriptional stress signatures in treated samples. Retinoic acid demonstrated pathway-selective responses. High-dose treatment showed marked enrichment of anoikis-associated gene set, with comparatively lower enrichment scores for the remaining pathways. The mid dose similarly exhibited strong enrichment of the anoikis-associated gene set. In contrast, the low dose showed concurrent activation of enrichment of ferroptosis- and anoikis-associated gene sets, with reduced activity in apoptosis and macroautophagy. Methanol at high dose exhibited moderate enrichment of the macroautophagy-associated gene set, with limited enrichment of the other pathway gene sets. Glycolic acid low dose clustered with methanol low dose, and both conditions displayed increased macroautophagy activity. Valproic acid low and mid doses clustered together and showed enrichment of ferroptosis and anoikis, with the low dose exhibiting particularly strong anoikis activity. Caffeine responses were dose specific. The low dose showed enrichment of apoptosis- and macroautophagy-associated gene sets. The mid dose showed minimal pathway enrichment. High dose displayed moderate macroautophagy enrichment. Across all doses, bosentan exhibited moderate enrichment of ferroptosis- and macroautophagy-associated gene sets, with comparatively weak enrichment of the apoptosis-associated gene set.

**Fig 1.**
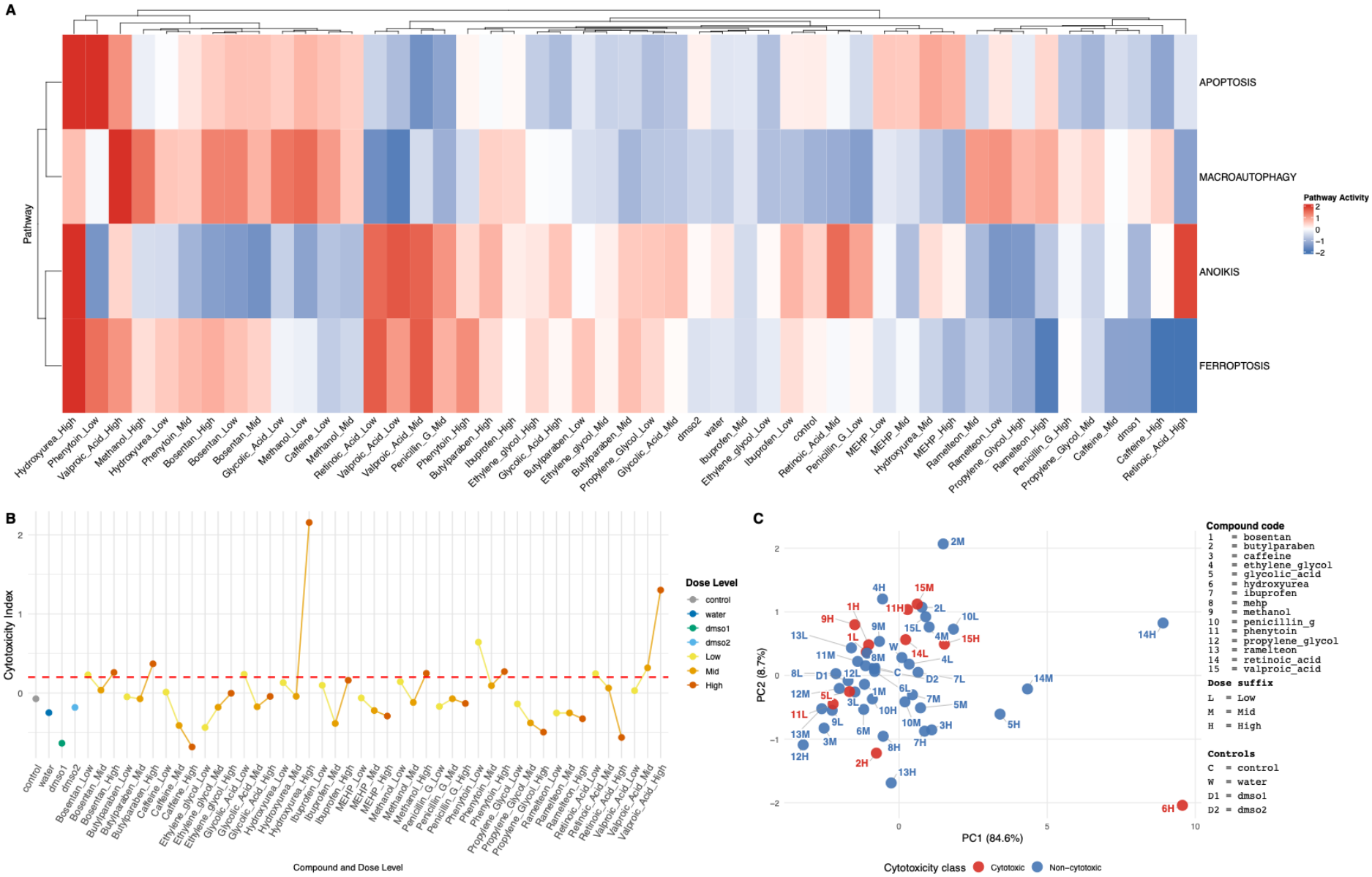
Transcriptomic and morphological profiling of compound-induced cytotoxic responses. **A.** Heatmap showing z-score–scaled Gene Set Variation Analysis (GSVA) enrichment scores for apoptosis, ferroptosis, macroautophagy, and anoikis pathways. Hierarchical clustering reveals compound- and dose-specific transcriptional stress-response signatures. **B.** Dose–response trends of the Cytotoxicity Index (CI) across compounds. Each line connects low, mid, and high doses for a given compound, illustrating changes in transcriptional cytotoxic stress derived from GSVA-based pathway activity scores. The dotted red line denotes the control-based cytotoxicity threshold (mean control CI + 2 SD), above which conditions are classified as transcriptionally cytotoxic. **C.** Principal Component Analysis (PCA) of the seven selected morphological features. Each point represents one compound-dose condition, colored by transcriptional cytotoxicity class and labeled with a compound code and dose level. The code key is shown in the legend.

**Fig 2.**
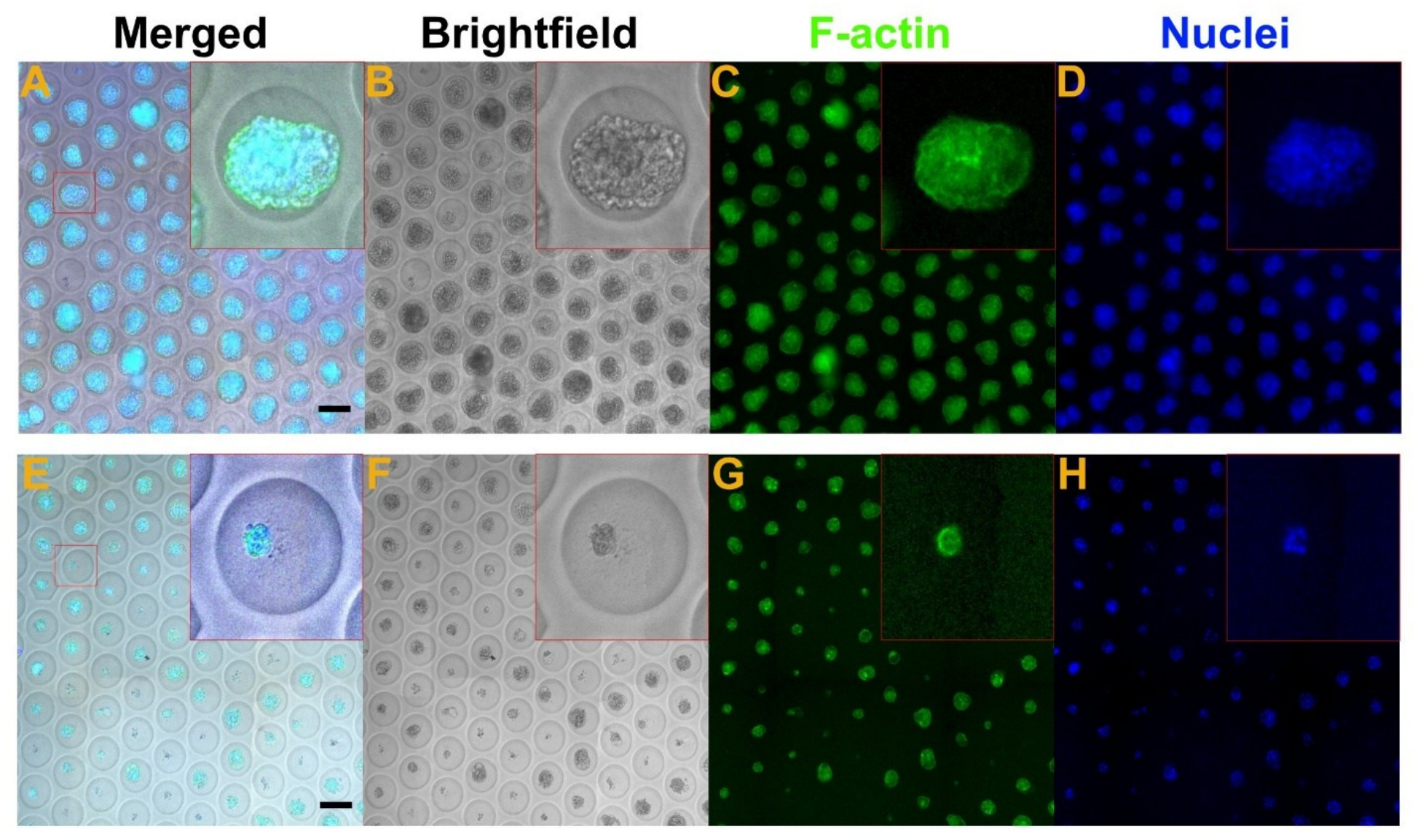
High-throughput phenotypic profiling of structural remodeling in mESC-derived embryoid bodies (EBs). Representative fluorescence microscopy grids showing 3D microtissue morphology at 120 hours post-seeding under baseline and high cytotoxic conditions. **A–D.** Untreated control EBs exhibiting uniform, spherical self-organization and robust architectural size within the agarose microwell arrays. **E–H.** Phenotypic collapse of EBs following exposure to high-dose hydroxyurea (350 µM) characterized by a high degree of microtissue condensation and aggregate shrinkage. Columns from left to right represent the composite multi-channel image (Merged), brightfield structural transmission (Brightfield), F-actin cytoskeletal borders (F-actin, Phalloidin-488, green), and nuclear organization (Nuclei, Hoechst, blue). Red squares indicate the spatial location of the high-magnification single-microwell insets displayed in the upper right corner of each panel. Scale bars = 200 µm.

To quantitatively summarize pathway-level stress responses, a CI was calculated by averaging scaled enrichment scores of apoptosis, ferroptosis, macroautophagy, and anoikis. This composite metric enabled direct comparison of aggregate cell-death-associated transcriptional stress across compounds and doses (Figure 1b). In this context, we defined cytotoxicity as CI exceeding the control mean plus two standard deviations (CI > 0.201). Using this criterion, 11 compound–dose conditions were classified as transcriptionally cytotoxic (Figure 1b). CI values varied substantially across treatments. Valproic acid displayed a monotonic increase in CI from low to high dose (Figure 1b). Control and solvent conditions (DMSO1, DMSO2, and water) showed consistently low CI values below zero, confirming low relative enrichment of the selected stress-associated gene sets under baseline conditions. Most compounds, however, exhibited non-monotonic responses. Bosentan demonstrated higher CI at low dose compared to mid dose, with a modest increase at high dose (Figure 1b). Butylparaben showed negative CI values at low and mid doses, with elevation above zero at high dose. Caffeine exhibited near-zero CI at low dose, followed by progressive reduction at mid and high doses (Figure 1b).

Ethylene glycol displayed a monotonic increase in CI across doses (Figure 1b). Glycolic acid showed a positive CI at low dose, reduction below zero at mid dose, and partial recovery at high dose, remaining below baseline. Hydroxyurea demonstrated a biphasic response, with modest activation at low dose, suppression at mid dose, and a sharp increase at high dose, reaching the highest CI observed (Figure 1b). Ibuprofen exhibited a non-monotonic pattern, with positive CI at low and high doses and suppression at mid dose. MEHP showed a monotonic decline in CI across doses, remaining below zero throughout. Phenytoin exhibited maximal apoptosis pathway enrichment at low dose, with attenuation at mid and high doses, indicating a non-monotonic response profile (Figure 1b). Propylene glycol, ramelteon, and retinoic acid demonstrated declining CI values with increasing dose (Figure 1b). While most cytotoxic conditions occurred at high dose, a subset of low- and mid-dose treatments exceeded the baseline-derived cytotoxic threshold, indicating early or non-monotonic stress activation (Figure 1b).

### 3.2. Morphological features alone partially separate transcriptionally cytotoxic conditions

We assessed whether the seven morphological descriptors alone could distinguish conditions classified as cytotoxic from those classified as non-cytotoxic based on the transcriptomic CI. These descriptors spanned shrinkage-associated metrics (MeanRadius, Area), shape descriptors (Zernike_2_2, Eccentricity), compactness (FormFactor), and higher-order spatial descriptors (Zernike_6_0, Zernike_8_0). Principal component analysis was applied to these descriptors to test this separation. The first principal component captured the majority of variance (84.6%), with the second component explaining an additional 8.7% (Figure 1c). Control and vehicle conditions (control, DMSO1, DMSO2, and water) clustered near the origin of the embedding, whereas exposure conditions were distributed across both principal components (Figure 1c). When stratified by the defined cytotoxicity class, cytotoxic and non-cytotoxic conditions showed only partial separation along PC1. The largest PC1 scores were observed for retinoic acid (high), classified as non-cytotoxic based on the transcriptomic CI, and hydroxyurea (high), classified as cytotoxic by the same criterion (Figure 1c). These two conditions accounted for most of the variation captured on the primary axis. High-throughput imaging visually confirmed this phenotypic divergence. Compared to the robustly filled microwells of the untreated controls showcasing well-formed EBs, high-dose hydroxyurea exposure resulted in severe microtissue fragmentation and aggregate shrinkage (Figure 2). Conversely, cytotoxic conditions including phenytoin (low), bosentan (low) and butylparaben (high) mapped close to the vehicle cluster (Figure 1c). The relationship between morphological magnitude and transcriptional cytotoxicity was therefore examined across the full compound–dose panel. Pearson correlation between morphological distance and CI reached r = 0.33 (p = 0.028), whereas the rank-based Spearman coefficient fell to ρ = −0.15 (p = 0.32). Hydroxyurea high dose combined a large morphological distance with the highest CI in the dataset. Retinoic acid mid dose also exhibited a large morphological distance yet remained below the cytotoxic threshold. Retinoic acid high dose and glycolic acid high dose also produced substantial morphological shifts without crossing the CI threshold. Several cytotoxic conditions clustered at low morphological distances, overlapping the point cloud of non-cytotoxic treatments. The positive Pearson estimate tracked a single extreme point, while the near-zero Spearman coefficient showed no rank alignment between morphological magnitude and transcriptional cytotoxicity (Supplementary Figure 3c).

To evaluate whether the full morphological feature set carried comparable structure, we repeated the PCA on all aggregated high-content morphological profiling features (Supplementary Figure 3a). PC1 accounted for 52.1% of the total variance, with exposure conditions distributed across the embedding (Supplementary Figure 3a). Hydroxyurea (high) again exhibited the strongest displacement from the vehicle cluster along PC1. Low- and mid-dose conditions showed more modest dispersion, although a subset of compounds separated independently of dose magnitude. A subset of treatments also dispersed along PC2 (Supplementary Figure 3a).

### 3.3. How selected morphological features correlate with transcriptional cytotoxicity index

Each selected morphological feature was tested for its univariate correlation with the CI across all compound–dose conditions. Four features showed significant negative correlations with the CI (Figure 3a-d). MeanRadius showed the strongest negative correlation (r = −0.42, p = 0.003) (Figure 3a), followed by area (r = −0.36, p = 0.011) (Figure 3b). Zernike_2_2 (r = −0.32, p = 0.024) (Figure 3c) and Eccentricity (r = −0.32, p = 0.025; Figure 3d) also showed significant negative correlations. Three features showed significant positive correlations with the CI (Figure 3e-g). Zernike_6_0 showed the strongest positive correlation (r = 0.35, p = 0.013; Figure 3f). FormFactor (r = 0.29, p = 0.044) (Figure 3e) and Zernike_8_0 (r = 0.29, p = 0.043) (Figure 3g) showed weaker positive correlations. Overall, cell size and shape features decreased with increasing CI, whereas higher-order Zernike moments and FormFactor increased. Supplementary Figure 2d summarizes the correlations between all CellProfiler-derived morphological features and the CI.

**Fig 3.**
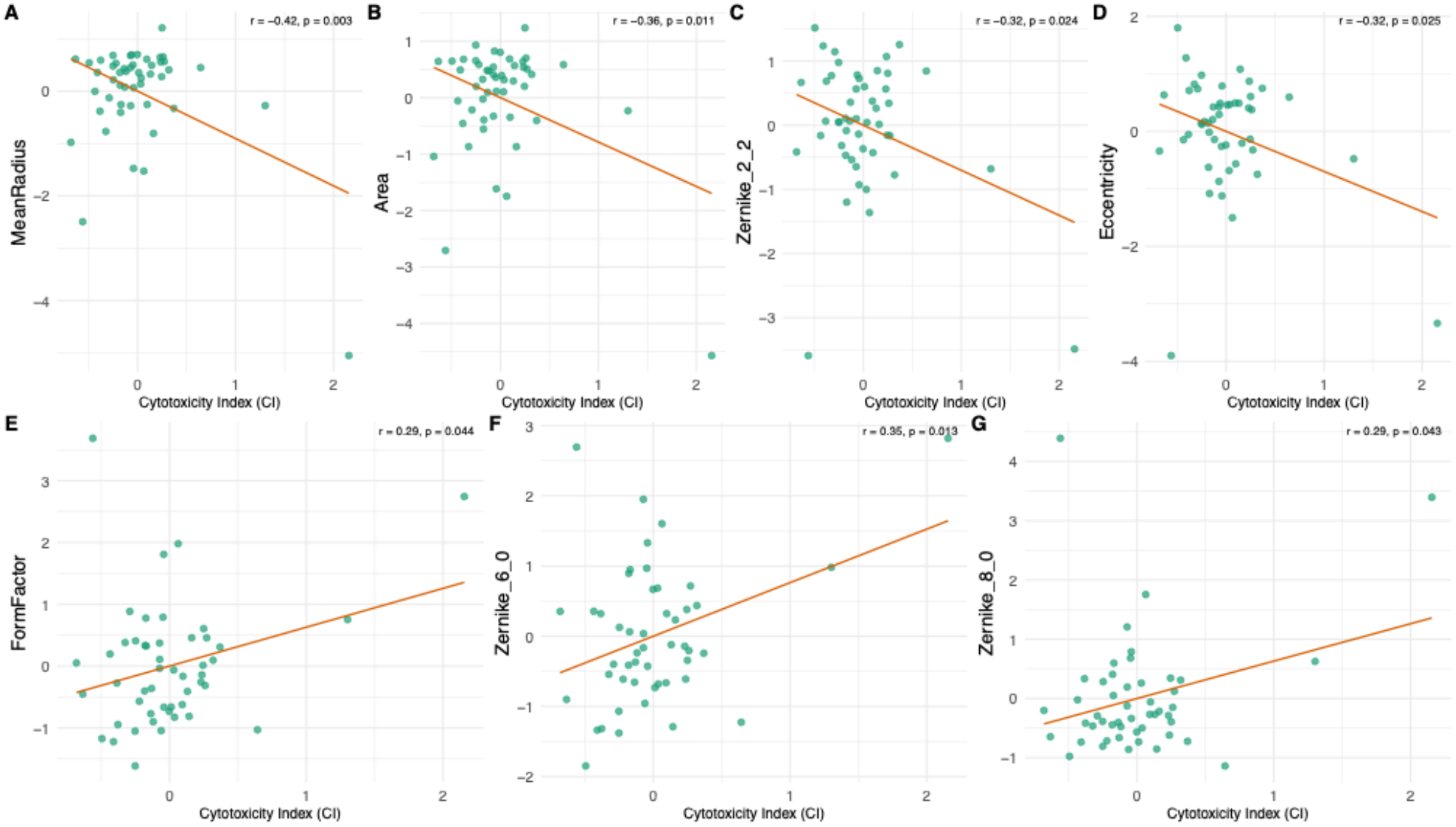
Scatter plots show associations between selected CellProfiler-derived morphological features and the Cytotoxicity Index (CI) across the 49 compound–dose conditions. (A–B) Shrinkage-associated metrics, MeanRadius and Area, exhibit significant negative correlations with CI. (C–D) Shape descriptors Zernike_2_2 and Eccentricity are also negatively correlated with CI. (E) FormFactor shows a weak but significant positive correlation with CI. (F–G) Higher-order structural features Zernike_6_0 and Zernike_8_0 show significant positive correlations with CI. Each green point represents one compound–dose condition. The orange line in each panel is the ordinary least-squares linear regression fit. Pearson correlation statistics (r and P) are printed in the upper-right corner of each panel.

### 3.4. Empirical Points-of-Departure show asymmetric detection and modality specific dose-response

The relationship between the two readouts was further evaluated to determine whether their integration enhances the resolution of *in vitro* mESC developmental toxicity screening. A compound-specific empirical PoD was derived for each readout, defined as the lowest tested concentration whose mean response across replicates first exceeded the BMR. The BMR was set at one standard deviation above the mean of the vehicle-control response. It was computed separately for the transcriptional CI and the morphological distance. Because both readouts are derived from z-scored quantities, the BMR is dimensionless: 0.044 for the CI and 1.015 for the morphological distance. Per-compound PoDs are reported in concentration units (µM) and represent the lowest dose at which the readout response exceeded baseline variability. This empirical, non-parametric formulation was adopted because the three-dose study design does not support parametric benchmark-dose modeling, which conventionally requires at least five test concentrations per compound. The framework follows recommendations for protective transcriptomic PoD derivation in short-term *in vitro* studies(Page-Lariviere et al., 2019; Reardon et al., 2023).

Empirical Points-of-Departure were derived for 9 of 15 compounds using the transcriptional readout and 14 of 15 using the morphological readout. Detection cross-tabulation showed 8 compounds with above-threshold responses in both readouts, 1 in transcriptomics alone (bosentan) and 6 in morphology alone (Figure 4). Per-compound dose-response trajectories varied widely in shape across the panel (Figure 4). Hydroxyurea showed steep increases in both readouts at the highest dose. Retinoic acid produced a marked morphological increase across all three doses with little transcriptional shift. Three compounds (bosentan, butylparaben and ethylene glycol) showed morphological profiles that peaked at the mid dose. Five compounds (ibuprofen, MEHP, methanol, phenytoin and valproic acid) showed the opposite pattern, with morphology dipping at the mid dose before recovering at the high dose. Caffeine produced a clear monotonic increase in morphological distance across doses. The transcriptional CI for caffeine showed a decline across the three doses (Figure 4). Valproic acid produced an almost similar trend of dose-response patterns in the two readouts, characterized by a steady increase after the mid-dose (Figure 4). Cross-modality Spearman correlation between the two per-compound ρ vectors was ρ = −0.36, *P* = 0.19 (Supplementary Figure 4), indicating that no statistically significant agreement was observed between the two readouts in whether individual compounds showed consistent directional dose-responses.

**Fig 4.**
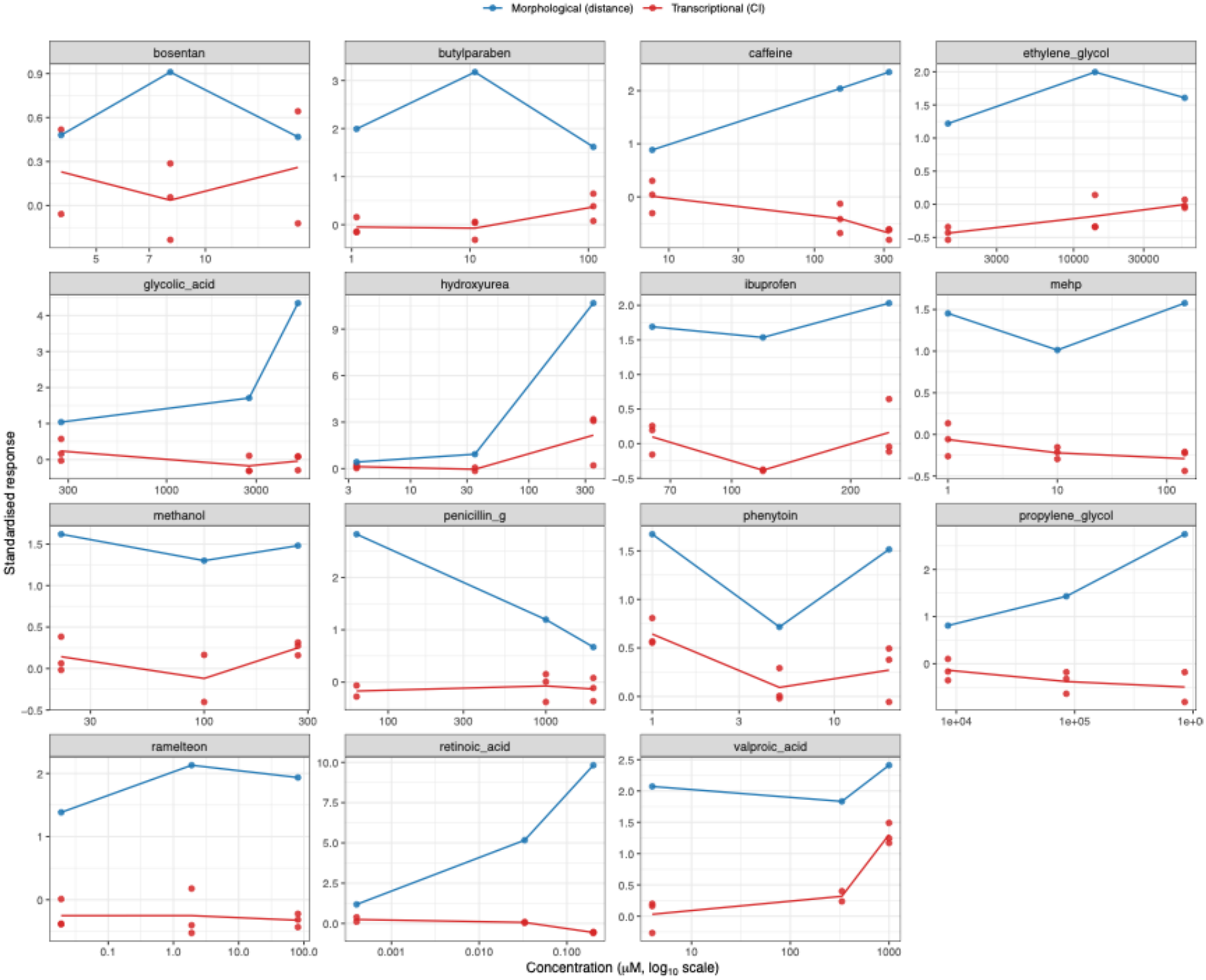
Per-compound dose-response trajectories for transcriptional and morphological readouts across the 15 compounds. Each panel shows one compound, with concentration on the x-axis (µM, log₁₀ scale) and the standardized response on the y-axis. The standardized response represents the z-score scaling of integrated morphological and transcriptomic profiles. Red points denote per-replicate transcriptional CI values; blue points denote per-condition morphological distances from the vehicle-control centroid in the seven-feature space. Lines connect the per-dose means within each readout. Each panel uses an independent y-axis range to preserve trajectory shape across compounds with different effect magnitudes. Concentrations correspond to the Low, Mid and High doses tested per compound (typically two to three transcriptional replicates per dose, one condition-level morphological summary per dose). The morphological distance is the Euclidean distance between each condition’s seven-feature vector and the centroid of the four vehicle-control conditions (water, DMSO1, DMSO2, untreated control).

### 3.5. Complementary transcriptional and morphological PoDs flag *in vivo* developmental toxicity at sub-Cmax exposures

The transcriptional and morphological PoD derived from the 3D mESC model were benchmarked against *in vivo* developmental toxicity outcomes from the Daston exposure-based validation list. For each compound, the published binary teratogen classification and the maternal positive Cmax were used as *in vivo* references for binary classification and continuous concordance analyses, respectively. Binary classification of compounds as developmental toxicants achieved broadly comparable performance from both readouts. Among compounds with a finite PoD, the tPoD reached an AUC of 0.71 (9 compounds) and the mPoD an AUC of 0.65 (14 compounds, Figure 5a). On the 8 compounds with finite PoDs in both readouts, the paired AUCs were 0.67 and 0.50, respectively, and did not differ significantly (DeLong P = 0.535). At the threshold maximizing balanced accuracy, the tPoD recovered balanced accuracy 0.86, sensitivity 0.71, specificity 1.00, and Matthews correlation coefficient 0.60 (Figure 5b). Equivalent metrics for the mPoD were 0.70, 0.40, 1.00, and 0.40, respectively (Figure 5b). Both readouts achieved perfect specificity at their optimal threshold. This means neither produced false-positive classifications among the *in vivo* non-teratogens with a finite PoD (2 for the tPoD and 4 for the mPoD). At these thresholds, the tPoD correctly classified 5 of the 7 teratogens with a finite tPoD, and the mPoD 4 of the 10 with a finite mPoD.

**Fig 5.**
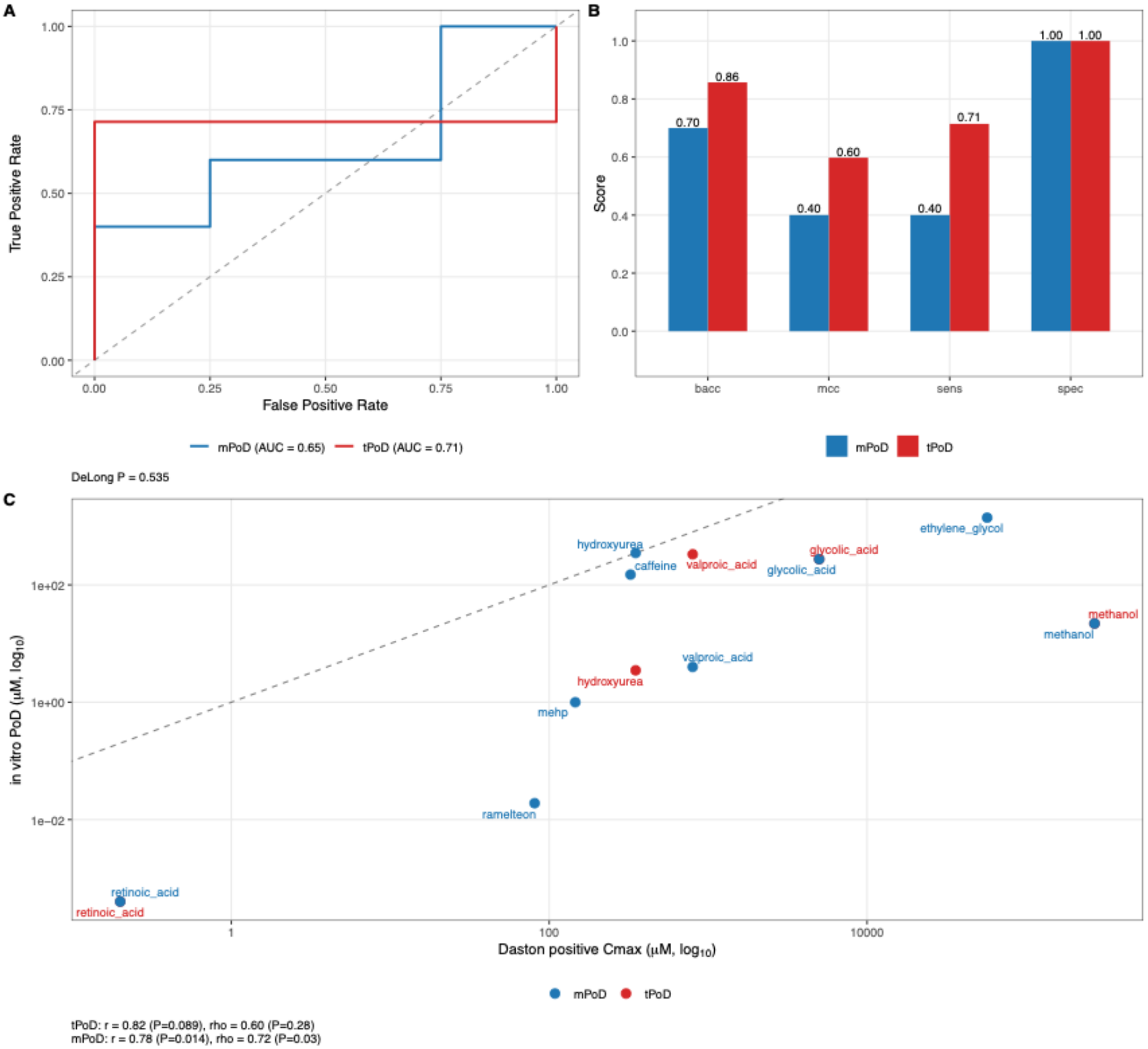
Translational benchmarking of *in vitro* Points-of-Departure against *in vivo* developmental toxicity outcomes from the Daston exposure-based validation list. **A.** Receiver operating characteristic (ROC) curves for binary classification of compounds as developmental toxicants, using the negative log10 of the in vitro PoD as the discriminant score. ROC curves are based on modality-specific subsets (tPoD, n = 9; mPoD, n = 14), whereas the DeLong test uses only the overlapping compounds (n = 8). **B.** Classification metrics at the threshold maximizing balanced accuracy for each readout: balanced accuracy (bacc), Matthews correlation coefficient (mcc), sensitivity (sens) and specificity (spec). Red bars correspond to tPoD, and blue bars correspond to mPoD. Numerical values are printed above each bar. **C.** Continuous concordance between the in vitro PoD and the maternal positive Cmax from the Daston validation list. Red points correspond to tPoD (n = 5 compounds), and blue points correspond to mPoD (n = 9 compounds). Each labeled point is a compound with both an empirical in vitro PoD and a positive Cmax in the Daston panel. The dashed diagonal marks y = x. Points below the diagonal indicate in vitro PoDs lower than the corresponding in vivo Cmax.

Continuous concordance with the maternal positive Cmax was assessed for the nine Daston-positive compounds, of which five had a finite tPoD and all nine a finite mPoD (Figure 5c). The mPoD reached Pearson *r* = 0.78 (*P* = 0.014) and Spearman ρ = 0.72 (*P* = 0.03) on log10-transformed values, both statistically significant. The transcriptional PoD reached Pearson *r* = 0.82 (*P* = 0.089) and Spearman ρ = 0.60 (*P* = 0.28), with the smaller sample size precluding statistical significance despite the higher Pearson estimate (Figure 5c). Most points in Figure 5c sit below the y = x diagonal, indicating that *in vitro* PoDs were systematically lower than the corresponding *in vivo* maternal Cmax.

## 4. Discussion

This study established an integrated multiscale framework for quantifying compound-induced cytotoxic stress in EBs. 2D monolayer samples were excluded from all downstream analyses due to both technical and biological incompatibilities with this framework. Technically, their planar architecture precludes the extraction of comparable 3D morphological descriptors. Biologically, principal component analysis (Supplementary Figure 5) revealed profound transcriptomic divergence between the two culture formats, with 2D samples clustering distinctly from all 3D microtissues. Retaining these monolayers would have introduced a dominant, architecture-driven axis of variation, ultimately confounding the detection of treatment-specific molecular and structural responses within the 3D system.

The CI integrated enrichment scores for four complementary cell death- and stress-associated pathways, namely apoptosis, ferroptosis, macroautophagy and anoikis, into a single transcriptional stress axis, allowing direct comparison across compounds and doses (Figure 1a and b). Hierarchical clustering revealed coordinated transcriptional enrichment patterns, with apoptosis clustering with macroautophagy and anoikis clustering with ferroptosis (Figure 1a). Hydroxyurea high dose displayed the broadest pathway activation across the panel. This profile is consistent with hydroxyurea’s mechanism as a ribonucleotide reductase inhibitor that triggers DNA replication stress and downstream cell-death programs in proliferating embryonic tissues (Banh & Hales, 2013; Kapor et al., 2021). CI dose-response trajectories were predominantly non-monotonic across compounds (Figure 1b), with low-dose peaks observed for phenytoin and biphasic profiles for hydroxyurea, ibuprofen, and glycolic acid. Such non-monotonic stress patterns are increasingly recognized in toxicology, where adaptive chemical responses can saturate or invert at higher doses (Evgenios et al., 2021; Ragu et al., 2023).

Having defined a transcriptional cytotoxicity axis, the relationship between morphological features and molecular stress was first interrogated through PCA of the seven curated morphological descriptors. While these features effectively captured the majority of structural variance with PC1 accounting for 84.6% of the total variance, they failed to provide a clear linear separation between cytotoxic and non-cytotoxic states. Instead, the substantial spatial overlap between these classes suggests that large-scale architectural remodeling in EBs is not exclusively associated with cell death-related transcriptional stress. This dissociation is best exemplified by the conditions anchoring the extremes of the morphological embedding. High-dose hydroxyurea, which induced the most severe transcriptional stress in our panel, represented one morphological extreme. High-dose retinoic acid exhibited similarly pronounced morphological separation along PC1, despite remaining below the transcriptomic CI-based cytotoxicity threshold (Figure 1c). These results point to biological distinction. While high-dose hydroxyurea likely triggers DNA replication stress with both molecular and structural consequences, the retinoic-acid response is consistent with its established role as a potent morphogen. In the latter case, the observed phenotypic shifts may reflect directed cellular differentiation or lineage-specific architectural reorganization that do not necessarily culminate in acute cytotoxicity. The statistical discordance between the two readouts further reinforces this decoupling. Although we observed a significant Pearson correlation between morphological distance and CI (r = 0.33, P = 0.028) (Supplementary Figure 3c), the near-zero Spearman rank correlation (ρ = −0.15, P = 0.32) (Supplementary Figure 3c), reveals that the linear association was driven by high-magnitude conditions such as hydroxyurea rather than a consistent, panel-wide rank concordance. Ultimately, this lack of rank-order alignment suggests that morphological features cannot serve as a reliable quantitative surrogate for molecular stress in EBs under the conditions and limited dataset size examined here. This apparent disconnect is consistent with reports that imaging and gene-expression profiles capture complementary rather than equivalent biology (Bao et al., 2022; Haghighi et al., 2022; Way et al., 2022), reflecting the complex reality that transcriptomic reprogramming and architectural remodeling represent distinct, non-redundant dimensions of the cellular state. Morphological remodeling can arise downstream of transcriptional reprogramming, but it may also reflect post-transcriptional regulation, protein-level dynamics, or rapid signaling events that are not directly captured by mRNA abundance (Haghighi et al., 2022; Tang et al., 2024; Way et al., 2022). Conversely, pronounced transcriptional reprogramming does not necessarily translate into detectable morphological changes (Liu et al., 2016).

While the global morphology–transcriptomics alignment was imperfect, univariate analysis at the feature level revealed mechanistically interpretable patterns (Figure 3). We observed that shrinkage-associated features such as MeanRadius and Area exhibited the strongest negative correlations with CI (Figure 3a and b), indicating that projected aggregate size decreased as the CI-derived transcriptional stress score increased. Similarly, the decline in shape descriptors like Eccentricity and Zernike_2_2, a lower-order moment measuring structural elongation and axial asymmetry, indicates increasing alterations in aggregate shape with increasing transcriptional cytotoxicity (Figure 3c and 3d). In contrast, the positive correlation of higher-order spatial descriptors, namely Zernike_6_0 and Zernike_8_0, with the CI (Figure 3f and 3g) provides distinct mechanistic insight. As rotationally symmetric, high-order radial polynomials, these Zernike moments capture increasingly detailed spatial variation in the aggregate profile. Their positive association with CI may reflect increased morphological irregularity or spatial complexity under elevated transcriptional stress conditions. However, attributing these features to specific processes such as apoptotic blebbing or autophagic vacuolation would require parallel high-resolution imaging or functional validation. These findings demonstrate that while global morphological shifts may be driven by diverse biological processes, specific univariate features provide a granular, phenotypic correlate of the CI-derived transcriptional stress response.

To evaluate whether their integration enhances the resolution of in vitro developmental toxicity screening, the sensitivity and concordance of the two readouts were compared across the 15-compound panel. Empirical PoD analysis revealed a pronounced asymmetry in detection. Morphological profiling returned a finite mPoD for 14 of 15 compounds, whereas transcriptomics returned a finite tPoD for 9 (Figure 4). These counts describe responsiveness relative to the benchmark response of each modality, which is a different property from the ability to classify in vivo outcomes. On the classification axis the ordering was reversed, with the tPoD exceeding the mPoD in both AUC and sensitivity (Figure 5a and 5b). Morphology therefore crossed its modality-specific threshold for more compounds, while the transcriptional readout discriminated teratogens more effectively among the compounds it detected. Each benchmark response is referenced to its own control distribution, so the detection counts do not establish that either modality responds at systematically lower concentrations. The classification advantage of the tPoD is nonetheless consistent with reports that transcriptomic points-of-departure capture toxicologically relevant perturbation in short-term exposure studies (Page-Lariviere et al., 2019; Reardon et al., 2023). Per-compound dose-response trajectories highlighted the complex, compound-specific relationship between these two modalities (Figure 4). Retinoic acid, for example, produced a marked morphological rise across all three doses without any corresponding transcriptional shift. This divergence is consistent with retinoic acid’s established role as a developmental morphogen rather than an overt cytotoxicant (Vrij et al., 2022), demonstrating that profound architectural remodeling can occur independently of canonical cell-death pathway activation. Bosentan, butylparaben and ethylene glycol displayed non-monotonic morphological profiles with mid-dose peaks (Figure 4). Ibuprofen, MEHP, methanol, phenytoin and valproic acid showed the opposite trough-at-mid morphological pattern (Figure 4). The Spearman correlation between the two per-compound monotonicity vectors did not reach statistical significance (ρ = −0.36, P = 0.19; Supplementary Figure 4), indicating that the two modalities did not show statistically significant agreement in unidirectional dose-response behavior across the tested compounds. Nevertheless, hydroxyurea elicited increasing responses in both modalities, particularly at the highest dose. This agreement is consistent with the established action of hydroxyurea as a ribonucleotide reductase inhibitor that induces DNA replication stress and can elicit cell death-associated responses in proliferating embryonic tissues. Overall, this pattern of broad divergence with compound-specific exceptions suggests that multimodal profiling is most informative when compounds concurrently engage molecular stress and structural remodeling. Single-modality screens may overlook compounds whose primary action is restricted to one biological scale.

Translational benchmarking against the Daston exposure-based validation list indicated that both empirical PoDs function as predictors of *in vivo* developmental toxicity, with subtle differences in their respective strengths. The two readouts achieved comparable AUCs (tPoD = 0.71, mPoD = 0.65; DeLong P = 0.535; Figure 5a). Both also reached perfect specificity at their optimal threshold, meaning neither generated false-positive classifications among the *in vivo* non-teratogens with a finite PoD (Figure 5b). The tPoD nevertheless captured a larger fraction of the true teratogens than the mPoD (sensitivity 0.71 versus 0.40; Figure 5b). This advantage concerns classification of *in vivo* outcomes rather than the number of compounds detected, and is consistent with evidence that transcriptomic readouts capture toxicologically relevant perturbation in short-term *in vitro* studies (Krewski et al., 2020; Page-Lariviere et al., 2019). Although derived from a non-parametric three-dose design, the framework appears to recover biologically meaningful potency rankings.

When comparing these *in vitro* PoDs against *in vivo* maternal Cmax (Figure 5c), most values fell one to three log units below the line of unity. This downward offset means that the *in vitro* PoDs were lower than the maternal Cmax values reported at *in vivo* effect levels. Comparable offsets have been reported for transcriptomic endpoints, where PoDs from short-term exposures fell below chronic effect concentrations in fish exposed to estrogenic chemicals (Page-Lariviere et al., 2019). The offset reported here spans two different exposure metrics, a nominal *in vitro* concentration and a maternal plasma concentration. Its magnitude therefore reflects the difference between those metrics as well as the sensitivity of the assay. Between the two modalities, both readouts produced numerically comparable Pearson correlations with *in vivo* Cmax (tPoD r = 0.82; mPoD r = 0.78). However, only the mPoD reached statistical significance, driven strictly by the larger number of compounds available for that comparison (n = 9 versus n = 5). This sample-size asymmetry precludes firm conclusions regarding which readout offers superior continuous concordance with *in vivo* potency. Ultimately, the integration of transcriptional and morphological PoDs establishes a robust exploratory framework. Transitioning this platform into a formal risk assessment tool will require validation across broader compound panels and the application of explicit pharmacokinetic scaling to extrapolate *in vitro* concentrations to *in vivo* administered doses.

## 5. Study limitations

A primary constraint of this study is the reliance on a single exposure time point, which restricts characterization of the temporal dynamics of developmental toxicity. Incorporating repeated-dose frameworks in future iterations would be essential to distinguish transient adaptive signals from cumulative structural damage. While the underlying analysis successfully leveraged 49 compound-dose conditions to characterize the intricate relationship between morphology and transcriptomics, the small sample size constrained the statistical power needed for a definitive comparison of predictive performance across modalities. The Cmax benchmarking also rests on a three-dose design. Most empirical PoDs fell on the lowest tested concentration, 7 of 9 for the tPoD and 11 of 14 for the mPoD. These values are therefore bounded by the tested dose range rather than estimated within it. A wider range extending to lower concentrations would be needed to locate the PoDs within the fitted curve.

From a biological standpoint, although EB formation followed a specialized protocol designed to elicit rosette-like self-organization (Vrij et al., 2022), we did not explicitly quantify the phenotypic yield or percentage of aggregates successfully achieving this complex morphology across our experimental batches. Fully resolving this efficiency would require extensive 3D volumetric reconstruction, an intensive requirement that directly conflicts with the rapid, high-throughput nature of our 2D imaging pipeline. As an indirect check, expression of canonical epiblast, polarization and extra-embryonic endoderm markers was examined in the control samples (Supplementary Figure 7). All twelve markers were expressed above the transcriptome-wide median, with mean percentile ranks from 64.6 for *Ocln* to above 99.9 for *Col4a1*. The basement membrane components *Col4a1*, *Lama1* and *Lamb1* ranked among the most highly expressed genes in the dataset, with *Gata6* and *Sox17* above the 95th percentile. *Pou5f1*, *Nanog* and *Sox2* sat at more moderate ranks of 90.5, 75.4 and 71.4. These expression profiles are consistent with molecular programmes associated with the expected lineages and basement membrane components, but do not establish their spatial organization or the proportion of aggregates achieving rosette morphology. Furthermore, our morphological profiling relied exclusively on image-based architectural features of EBs rather than functional live/dead measurements across all conditions. In this context, our operational classification of cytotoxicity was based on elevated cell death-associated transcriptional stress and does not confirm functional cytotoxicity, which would require independent validation using a cell-viability or cell-death assay. Such validation was beyond the scope of this study. Although incorporating viability dyes would provide valuable cytotoxicity information, doing so would substantially increase sample processing complexity and reduce overall assay throughput within the present screening framework. Future studies combining EBs with microengineered platforms compatible with both high-content and high-throughput 3D cell culture could enable the incorporation of volumetric measurements into developmental toxicity screening (Samal et al., 2021; Samal et al., 2020). On the analytical side, morphological features were median-collapsed per condition prior to integration. This aggregation removed within-condition variance and limited replicate-level statistical inference, though recovering per-EB variance in future work would enable more formal hypothesis testing regarding phenotypic heterogeneity.

Similarly, while the CI integrated four canonical cell stress pathways, it may underrepresent specific stress signatures such as DNA damage or the unfolded protein response. Expanding the stress-pathway library would further refine the molecular definition of cytotoxicity and provide a more comprehensive mapping of cellular perturbation.

## 6. Conclusions

This study presents a quantitative integrated framework that combines pathway-level transcriptomics and image-derived morphology to characterize developmental toxicity in 3D mESC-derived microtissues. Image-derived structural phenotypes serve only as partial surrogates of pathway-level cytotoxic stress, with rank-level concordance between modalities essentially absent (Figure 1c, Figure 4, Supplementary Figure 4). Image-based features nonetheless decompose into mechanistically interpretable axes of shrinkage, shape distortion, and higher-order surface reorganization. These axes provide phenotype-resolved insight into morphological remodeling associated with the CI-based transcriptional cytotoxicity classification (Figure 3). Translational benchmarking against the Daston validation panel showed that both transcriptional and morphological PoDs predict in vivo developmental toxicity. Both readouts reached perfect specificity among compounds with a finite PoD, with complementary strengths in classification and continuous concordance (Figure 5a–c). PoDs derived from both readouts generally fell below maternal Cmax within this dataset. Establishing protective behavior would require pharmacokinetic scaling, which was not applied here. Combining the two modalities yields a more comprehensive and mechanistically informed platform than either alone. This supports integrated transcriptomic–morphological profiling as a next-generation tool for early-stage developmental toxicity screening.

## Data Availability

The RNA-sequencing data generated in this study have been deposited in ArrayExpress, hosted by the European Bioinformatics Institute (EMBL-EBI), under accession number E-MTAB-18121. Imaging data are available from the corresponding author upon reasonable request.

## Declaration of Generative AI Use

During the preparation of this manuscript, the authors used ChatGPT, Claude Opus 5 and Google Gemini to improve clarity, readability, grammatical accuracy and developing and refining code used to generate figures. After using these tools, the authors reviewed, edited and verified the content and take full responsibility for the content of the publication.

## Ethical standards

The manuscript does not contain clinical studies or patient data.

## References

Adeshakin, F. O., Adeshakin, A. O., Afolabi, L. O., Yan, D., Zhang, G., & Wan, X. (2021). Mechanisms for Modulating Anoikis Resistance in Cancer and the Relevance of Metabolic Reprogramming. Front Oncol, 11, 626577. 10.3389/fonc.2021.626577

Ashrafizadeh, M., Mohammadinejad, R., Tavakol, S., Ahmadi, Z., Roomiani, S., & Katebi, M. (2019). Autophagy, anoikis, ferroptosis, necroptosis, and endoplasmic reticulum stress: Potential applications in melanoma therapy. J Cell Physiol, 234(11), 19471–19479. 10.1002/jcp.28740

Banh, S., & Hales, B. F. (2013). Hydroxyurea exposure triggers tissue-specific activation of p38 mitogen-activated protein kinase signaling and the DNA damage response in organogenesis-stage mouse embryos. Toxicol Sci, 133(2), 298–308. 10.1093/toxsci/kft069

Bao, F., Deng, Y., Wan, S., Shen, S. Q., Wang, B., Dai, Q., Altschuler, S. J., & Wu, L. F. (2022). Integrative spatial analysis of cell morphologies and transcriptional states with MUSE. Nat Biotechnol, 40(8), 1200–1209. 10.1038/s41587-022-01251-z

Carlson, M. (2025). org.Mm.eg.db: Genome wide annotation for Mouse. In Bioconductor https://bioconductor.org/packages/3.21/data/annotation/html/org.Mm.eg.db.html

Castanza, A. S., Recla, J. M., Eby, D., Thorvaldsdottir, H., Bult, C. J., & Mesirov, J. P. (2023). Extending support for mouse data in the Molecular Signatures Database (MSigDB). Nat Methods, 20(11), 1619–1620. 10.1038/s41592-023-02014-7

Chandrasekaran, S. N., Ceulemans, H., Boyd, J. D., & Carpenter, A. E. (2021). Image-based profiling for drug discovery: due for a machine-learning upgrade? Nat Rev Drug Discov, 20(2), 145–159. 10.1038/s41573-020-00117-w

Chen, S., Zhou, Y., Chen, Y., & Gu, J. (2018). fastp: an ultra-fast all-in-one FASTQ preprocessor. Bioinformatics, 34(17), i884–i890. 10.1093/bioinformatics/bty560

Daston, G. P., Beyer, B. K., Carney, E. W., Chapin, R. E., Friedman, J. M., Piersma, A. H., Rogers, J. M., & Scialli, A. R. (2014). Exposure-based validation list for developmental toxicity screening assays. Birth Defects Res B Dev Reprod Toxicol, 101(6), 423–428. 10.1002/bdrb.21132

DeLong, E. R., DeLong, D. M., & Clarke-Pearson, D. L. (1988). Comparing the areas under two or more correlated receiver operating characteristic curves: a nonparametric approach. Biometrics, 44(3), 837–845.

Dolgalev, I. (2025). msigdbr: MSigDB Gene Sets for Multiple Organisms in a Tidy Data Format. https://igordot.github.io/msigdbr/

Evgenios, A., Damià, B., Despo, F.-K., Michael N., M., & Edward J., C. (2021). Contaminants of emerging concern and aquatic organisms: the need to consider hormetic responses in effect evaluations. Water Emerging Contaminants & Nanoplastics, 1(1), 2. https://www.oaepublish.com/articles/wecn.2021.01

Fabregat, A., Jupe, S., Matthews, L., Sidiropoulos, K., Gillespie, M., Garapati, P., Haw, R., Jassal, B., Korninger, F., May, B., Milacic, M., Roca, C. D., Rothfels, K., Sevilla, C., Shamovsky, V., Shorser, S., Varusai, T., Viteri, G., Weiser, J.,… D’Eustachio, P. (2018). The Reactome Pathway Knowledgebase. Nucleic Acids Res, 46(D1), D649–D655. 10.1093/nar/gkx1132

Galluzzi, L., Vitale, I., Aaronson, S. A., Abrams, J. M., Adam, D., Agostinis, P., Alnemri, E. S., Altucci, L., Amelio, I., Andrews, D. W., Annicchiarico-Petruzzelli, M., Antonov, A. V., Arama, E., Baehrecke, E. H., Barlev, N. A., Bazan, N. G., Bernassola, F., Bertrand, M. J. M., Bianchi, K.,… Kroemer, G. (2018). Molecular mechanisms of cell death: recommendations of the Nomenclature Committee on Cell Death 2018. Cell Death Differ, 25(3), 486–541. 10.1038/s41418-017-0012-4

Gene Ontology Consortium. (2021). The Gene Ontology resource: enriching a GOld mine. Nucleic Acids Res, 49(D1), D325–D334. 10.1093/nar/gkaa1113

Haghighi, M., Caicedo, J. C., Cimini, B. A., Carpenter, A. E., & Singh, S. (2022). High-dimensional gene expression and morphology profiles of cells across 28,000 genetic and chemical perturbations. Nat Methods, 19(12), 1550–1557. 10.1038/s41592-022-01667-0

Hansen, J., Xiong, Y., Siddiq, M. M., Dhanan, P., Hu, B., Shewale, B., Yadaw, A. S., Jayaraman, G., Tolentino, R. E., Chen, Y., Martinez, P., Beaumont, K. G., Sebra, R., Vidovic, D., Schurer, S. C., Goldfarb, J., Gallo, J. M., Birtwistle, M. R., Sobie, E. A.,… Iyengar, R. (2024). Multiscale mapping of transcriptomic signatures for cardiotoxic drugs. Nat Commun, 15(1), 7968. 10.1038/s41467-024-52145-4

Hanzelmann, S., Castelo, R., & Guinney, J. (2013). GSVA: gene set variation analysis for microarray and RNA-seq data. BMC Bioinformatics, 14, 7. 10.1186/1471-2105-14-7

Hofer, M., & Lutolf, M. P. (2021). Engineering organoids. Nat Rev Mater, 6(5), 402–420. 10.1038/s41578-021-00279-y

Ich. (2020). ICH harmonised guideline S5(R3): Detection of reproductive and developmental toxicity for human pharmaceuticals [Guideline (final version, adopted 18 February 2020)]. https://database.ich.org/sites/default/files/S5-R3_Step4_Guideline_2020_0218_1.pdf

Jiang, X., Stockwell, B. R., & Conrad, M. (2021). Ferroptosis: mechanisms, biology and role in disease. Nat Rev Mol Cell Biol, 22(4), 266–282. 10.1038/s41580-020-00324-8

Kanehisa, M., Furumichi, M., Sato, Y., Ishiguro-Watanabe, M., & Tanabe, M. (2021). KEGG: integrating viruses and cellular organisms. Nucleic Acids Res, 49(D1), D545–D551. 10.1093/nar/gkaa970

Kapor, S., Cokic, V., & Santibanez, J. F. (2021). Mechanisms of Hydroxyurea-Induced Cellular Senescence: An Oxidative Stress Connection? Oxid Med Cell Longev, 2021, 7753857. 10.1155/2021/7753857

Krewski, D., Andersen, M. E., Tyshenko, M. G., Krishnan, K., Hartung, T., Boekelheide, K., Wambaugh, J. F., Jones, D., Whelan, M., Thomas, R., Yauk, C., Barton-Maclaren, T., & Cote, I. (2020). Toxicity testing in the 21st century: progress in the past decade and future perspectives. Arch Toxicol, 94(1), 1–58. 10.1007/s00204-019-02613-4

Kueckelhaus, J., Frerich, S., Kada-Benotmane, J., Koupourtidou, C., Ninkovic, J., Dichgans, M., Beck, J., Schnell, O., & Heiland, D. H. (2024). Inferring histology-associated gene expression gradients in spatial transcriptomic studies. Nat Commun, 15(1), 7280. 10.1038/s41467-024-50904-x

Liu, Y., Beyer, A., & Aebersold, R. (2016). On the Dependency of Cellular Protein Levels on mRNA Abundance. Cell, 165(3), 535–550. 10.1016/j.cell.2016.03.014

Love, M. I., Huber, W., & Anders, S. (2014). Moderated estimation of fold change and dispersion for RNA-seq data with DESeq2. Genome Biol, 15(12), 550. 10.1186/s13059-014-0550-8

Lukonin, I., Zinner, M., & Liberali, P. (2021). Organoids in image-based phenotypic chemical screens. Exp Mol Med, 53(10), 1495–1502. 10.1038/s12276-021-00641-8

Mantziou, V., Baillie-Benson, P., Jaklin, M., Kustermann, S., Arias, A. M., & Moris, N. (2021). In vitro teratogenicity testing using a 3D, embryo-like gastruloid system. Reprod Toxicol, 105, 72–90. 10.1016/j.reprotox.2021.08.003

Mizushima, N., & Levine, B. (2020). Autophagy in Human Diseases. N Engl J Med, 383(16), 1564–1576. 10.1056/NEJMra2022774

Norman, T. M., Horlbeck, M. A., Replogle, J. M., Ge, A. Y., Xu, A., Jost, M., Gilbert, L. A., & Weissman, J. S. (2019). Exploring genetic interaction manifolds constructed from rich single-cell phenotypes. Science, 365(6455), 786–793. 10.1126/science.aax4438

NTP. (2018). In NTP Research Report on National Toxicology Program Approach to Genomic Dose-Response Modeling: Research Report 5. 10.22427/NTP-RR-5

Page-Lariviere, F., Crump, D., & O’Brien, J. M. (2019). Transcriptomic points-of-departure from short-term exposure studies are protective of chronic effects for fish exposed to estrogenic chemicals. Toxicol Appl Pharmacol, 378, 114634. 10.1016/j.taap.2019.114634

Patro, R., Duggal, G., Love, M. I., Irizarry, R. A., & Kingsford, C. (2017). Salmon provides fast and bias-aware quantification of transcript expression. Nat Methods, 14(4), 417–419. 10.1038/nmeth.4197

Piergiovanni, M., Mennecozzi, M., Barale-Thomas, E., Danovi, D., Dunst, S., Egan, D., Fassi, A., Hartley, M., Kainz, P., Koch, K., Le Devedec, S. E., Mangas, I., Miranda, E., Nyffeler, J., Pesenti, E., Ricci, F., Schmied, C., Schreiner, A., Stokar-Regenscheit, N.,… Whelan, M. (2025). Bridging imaging-based in vitro methods from biomedical research to regulatory toxicology. Arch Toxicol, 99(4), 1271–1285. 10.1007/s00204-024-03922-z

Pruteanu, L.-L., & Bender, A. (2023). Using Transcriptomics and Cell Morphology Data in Drug Discovery: The Long Road to Practice. ACS Medicinal Chemistry Letters, 14(4), 386–395. 10.1021/acsmedchemlett.3c00015

Putra, V. D. L., Kilian, K. A., & Knothe Tate, M. L. (2023). Biomechanical, biophysical and biochemical modulators of cytoskeletal remodelling and emergent stem cell lineage commitment. Communications Biology, 6(1), 75. 10.1038/s42003-022-04320-w

Ragu, S., Droin, N., Matos-Rodrigues, G., Barascu, A., Caillat, S., Zarkovic, G., Siberchicot, C., Dardillac, E., Gelot, C., Guirouilh-Barbat, J., Radicella, J. P., Ishchenko, A. A., Ravanat, J. L., Solary, E., & Lopez, B. S. (2023). A noncanonical response to replication stress protects genome stability through ROS production, in an adaptive manner. Cell Death Differ, 30(5), 1349–1365. 10.1038/s41418-023-01141-0

Reardon, A. J. F., Farmahin, R., Williams, A., Meier, M. J., Addicks, G. C., Yauk, C. L., Matteo, G., Atlas, E., Harrill, J., Everett, L. J., Shah, I., Judson, R., Ramaiahgari, S., Ferguson, S. S., & Barton-Maclaren, T. S. (2023). From vision toward best practices: Evaluating in vitro transcriptomic points of departure for application in risk assessment using a uniform workflow. Front Toxicol, 5, 1194895. 10.3389/ftox.2023.1194895

Robin, X., Turck, N., Hainard, A., Tiberti, N., Lisacek, F., Sanchez, J. C., & Muller, M. (2011). pROC: an open-source package for R and S+ to analyze and compare ROC curves. BMC Bioinformatics, 12, 77. 10.1186/1471-2105-12-77

Samal, P., Gubbins, E., van Blitterswijk, C., Truckenmüller, R., & Giselbrecht, S. (2021). Thin fluorinated polymer film microcavity arrays for 3D cell culture and label-free automated feature extraction [10.1039/D1BM00718A]. Biomaterials Science, 9(23), 7838–7850. 10.1039/D1BM00718A

Samal, P., Maurer, P., van Blitterswijk, C., Truckenmüller, R., & Giselbrecht, S. (2020). A New Microengineered Platform for 4D Tracking of Single Cells in a Stem-Cell-Based In Vitro Morphogenesis Model. Advanced Materials, 32(24), 1907966. 10.1002/adma.201907966

Samal, P., van Blitterswijk, C., Truckenmüller, R., & Giselbrecht, S. (2019). Grow with the Flow: When Morphogenesis Meets Microfluidics. Advanced Materials, 31(17), 1805764. 10.1002/adma.201805764

Schneidewind, T., Brause, A., Pahl, A., Burhop, A., Mejuch, T., Sievers, S., Waldmann, H., & Ziegler, S. (2020). Morphological Profiling Identifies a Common Mode of Action for Small Molecules with Different Targets. Chembiochem, 21(22), 3197–3207. 10.1002/cbic.202000381

Spinu, N., Cronin, M. T. D., Enoch, S. J., Madden, J. C., & Worth, A. P. (2020). Quantitative adverse outcome pathway (qAOP) models for toxicity prediction. Arch Toxicol, 94(5), 1497–1510. 10.1007/s00204-020-02774-7

Stirling, D. R., Swain-Bowden, M. J., Lucas, A. M., Carpenter, A. E., Cimini, B. A., & Goodman, A. (2021). CellProfiler 4: improvements in speed, utility and usability. BMC Bioinformatics, 22(1), 433. 10.1186/s12859-021-04344-9

Sutherland, J. J., Webster, Y. W., Willy, J. A., Searfoss, G. H., Goldstein, K. M., Irizarry, A. R., Hall, D. G., & Stevens, J. L. (2018). Toxicogenomic module associations with pathogenesis: a network-based approach to understanding drug toxicity. Pharmacogenomics J, 18(3), 377–390. 10.1038/tpj.2017.17

Tang, Q., Ratnayake, R., Seabra, G., Jiang, Z., Fang, R., Cui, L., Ding, Y., Kahveci, T., Bian, J., Li, C., Luesch, H., & Li, Y. (2024). Morphological profiling for drug discovery in the era of deep learning. Brief Bioinform, 25(4). 10.1093/bib/bbae284

Viant, M. R., Ebbels, T. M. D., Beger, R. D., Ekman, D. R., Epps, D. J. T., Kamp, H., Leonards, P. E. G., Loizou, G. D., MacRae, J. I., van Ravenzwaay, B., Rocca-Serra, P., Salek, R. M., Walk, T., & Weber, R. J. M. (2019). Use cases, best practice and reporting standards for metabolomics in regulatory toxicology. Nat Commun, 10(1), 3041. 10.1038/s41467-019-10900-y

Vrij, E., Rouwkema, J., LaPointe, V., van Blitterswijk, C., Truckenmuller, R., & Rivron, N. (2016). Directed Assembly and Development of Material-Free Tissues with Complex Architectures. Adv Mater, 28(21), 4032–4039. 10.1002/adma.201505723

Vrij, E. J., Scholte op Reimer, Y. S., Frias Aldeguer, J., Misteli Guerreiro, I., Kind, J., Koo, B.-K., van Blitterswijk, C. A., & Rivron, N. C. (2019). Chemically-defined induction of a primitive endoderm and epiblast-like niche supports post-implantation progression from blastoids. bioRxiv, 510396. 10.1101/510396

Vrij, E. J., Scholte Op Reimer, Y. S., Roa Fuentes, L., Misteli Guerreiro, I., Holzmann, V., Frias Aldeguer, J., Sestini, G., Koo, B. K., Kind, J., van Blitterswijk, C. A., & Rivron, N. C. (2022). A pendulum of induction between the epiblast and extra-embryonic endoderm supports post-implantation progression. Development, 149(20). 10.1242/dev.192310

Warkus, E. L. L., & Marikawa, Y. (2017). Exposure-Based Validation of an In Vitro Gastrulation Model for Developmental Toxicity Assays. Toxicological Sciences, 157(1), 235–245. 10.1093/toxsci/kfx034

Way, G. P., Natoli, T., Adeboye, A., Litichevskiy, L., Yang, A., Lu, X., Caicedo, J. C., Cimini, B. A., Karhohs, K., Logan, D. J., Rohban, M. H., Kost-Alimova, M., Hartland, K., Bornholdt, M., Chandrasekaran, S. N., Haghighi, M., Weisbart, E., Singh, S., Subramanian, A., & Carpenter, A. E. (2022). Morphology and gene expression profiling provide complementary information for mapping cell state. Cell Syst, 13(11), 911–923 e919. 10.1016/j.cels.2022.10.001

Wu, D., Yamada, K. M., & Wang, S. (2023). Tissue Morphogenesis Through Dynamic Cell and Matrix Interactions. Annu Rev Cell Dev Biol, 39, 123–144. 10.1146/annurev-cellbio-020223-031019

Yin, X., Mead, B. E., Safaee, H., Langer, R., Karp, J. M., & Levy, O. (2016). Engineering Stem Cell Organoids. Cell Stem Cell, 18(1), 25–38. 10.1016/j.stem.2015.12.005

Yuan, C. J., & Marikawa, Y. (2017). Developmental toxicity assessment of common excipients using a stem cell-based in vitro morphogenesis model. Food and chemical toxicology : an international journal published for the British Industrial Biological Research Association, 109(Pt 1), 376–385. 10.1016/j.fct.2017.09.023

Yuan, J., & Ofengeim, D. (2024). A guide to cell death pathways. Nature Reviews Molecular Cell Biology, 25(5), 379–395. 10.1038/s41580-023-00689-6

Zhang, P., Chen, W., Tran, T. N., Zhou, M., Carter, K. N., Kandel, I., Li, S., Hoi, X. P., Sun, Y., Lai, L., Youker, K., Song, Q., Yang, Y., Nikolos, F., Li, Z., Chan, K. S., Cooke, J. P., & Wang, G. (2025). Thor: a platform for cell-level investigation of spatial transcriptomics and histology. Nat Commun, 16(1), 7178. 10.1038/s41467-025-62593-1

