## Supporting Information for "Integrating Transcriptomic and Morphological Profiling for Developmental Toxicity Assessment in 3D Stem Cell-Derived Embryoid Bodies"

**Supplementary Table 1:** Concentrations of compounds from Daston list used in this study

| Number | Reagents | Low dose | Mid dose | High dose |
| --- | --- | --- | --- | --- |
| **1** | Retinoic Acid | 0.4 nM | 33 nM | 200 nM |
| **2** | Valproic Acid | 4 uM | 333 uM | 1 mM |
| **3** | Bosentan | 4 uM | 8 uM | 18 uM |
| **4** | Phenytoin | 1 uM | 5 uM | 20 uM |
| **5** | Ibuprofen | 63 uM | 120 uM | 250 uM |
| **6** | Penicillin G | 63 uM | 1 mM | 2 mM |
| **7** | Methanol | 22 uM | 100 uM | 270 uM |
| **8** | Caffeine | 7.7 uM | 150 uM | 325 uM |
| **9** | Hydroxyurea | 3.5 uM | 35 uM | 350 uM |
| **10** | Ethylene glycol | 1.4 mM | 14 mM | 57 mM |
| **11** | Propylene Glycol | 8.5 mM | 85 mM | 850 mM |
| **12** | Ramelteon | 19 nM | 1.9 uM | 81 uM |
| **13** | Glycolic Acid | 275 uM | 2.75 mM | 5 mM |
| **14** | Butylparaben | 1.1 uM | 11 uM | 110 uM |
| **15** | MEHP | 1 uM | 10 uM | 146 uM |

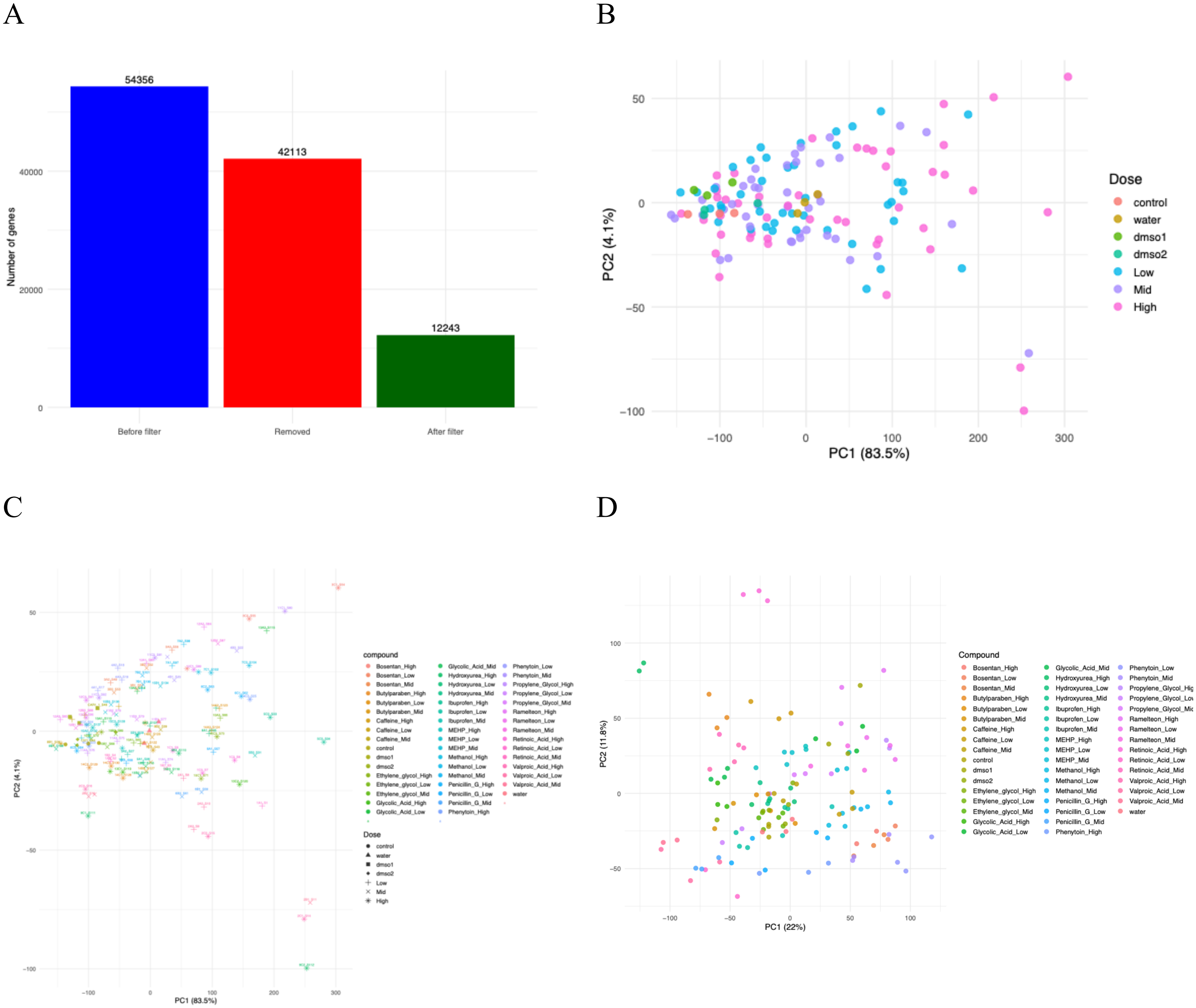


**Supplementary Figure 1. Gene level quality control. A.** Bar plot summarizing gene-level expression filtering. Genes with counts per million (CPM) greater than 1 in at least 75% of samples were retained for downstream analyses. **B.** Principal Component Analysis (PCA) of raw RNA-seq count data prior to normalization. Samples are colored by dose level as indicated in the legend. **C.** PCA of raw counts prior to normalization, used to inspect replicate consistency within treatment groups. Each point represents a single replicate, colored by compound and dose, shaped according to dose level and labelled with its sample identifier. **D.** PCA of DESeq2-normalized and variance-stabilized (VST) RNA-seq expression profiles showing global transcriptional variation across compounds and doses. Each point represents a sample, colored by compound and corresponding dose as indicated in the legend.

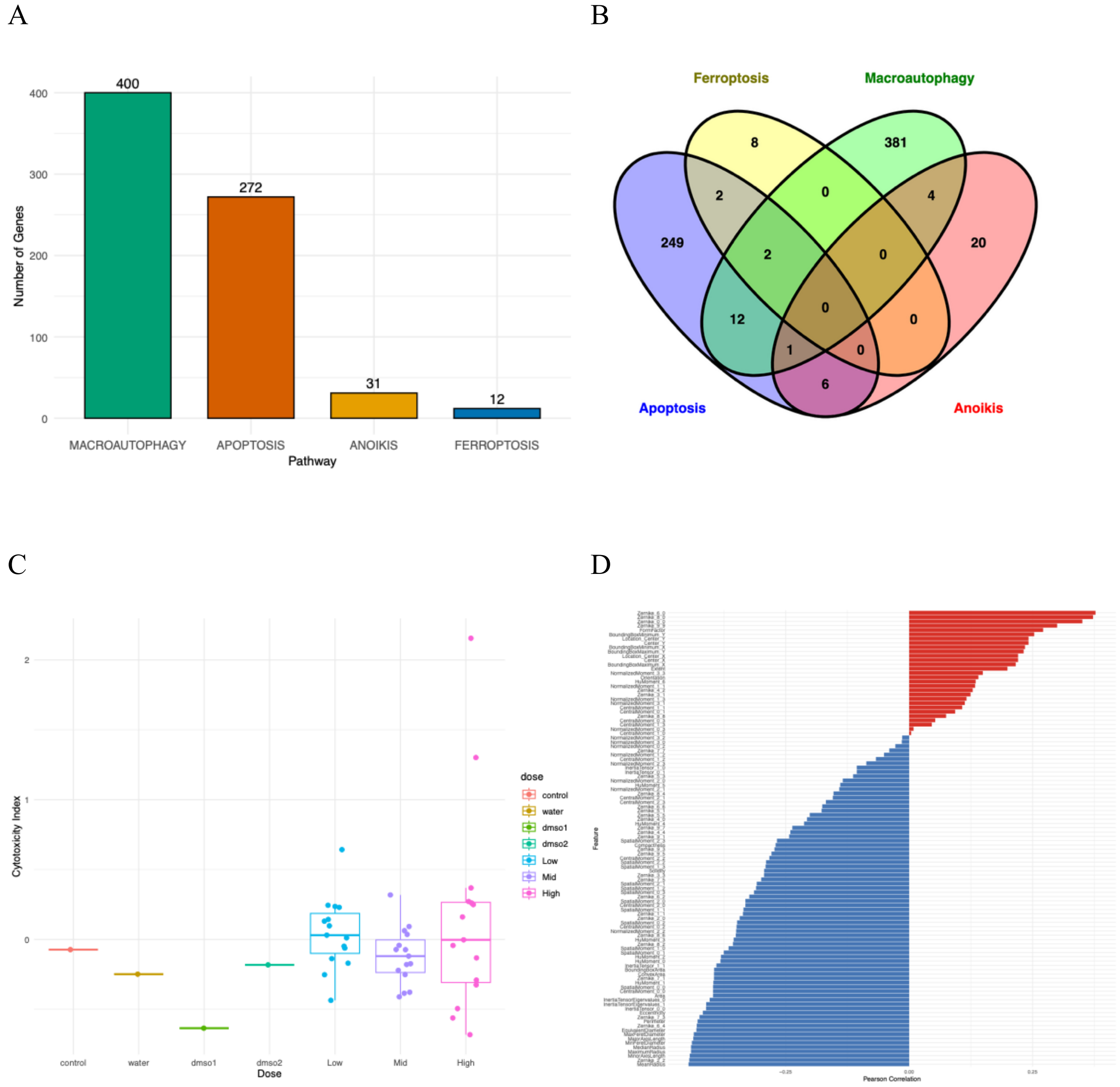


**Supplementary Figure 2. Characterization of cell-death–related pathways and global cytotoxicity patterns**. **A.** Bar plot showing the number of genes in each selected pathway: macroautophagy, apoptosis, anoikis, and ferroptosis. **B.** Venn diagram illustrating gene overlap among the four pathways, with macroautophagy and apoptosis showing the largest unique and shared genes. **C.** Box plots showing the distribution of the Cytotoxicity Index (CI) across all treatments and doses. **D.** Horizontal bar plot showing Pearson correlation coefficients between individual CellProfiler-derived morphological features and the Cytotoxicity Index (CI). Features are ordered by correlation strength, with positive correlations (red) indicating features that increase with increasing cytotoxicity and negative correlations (blue) indicating features that decrease as cytotoxic stress intensifies. The magnitude of the correlation reflects the strength of association, highlighting morphological parameters most strongly linked to transcriptional stress responses

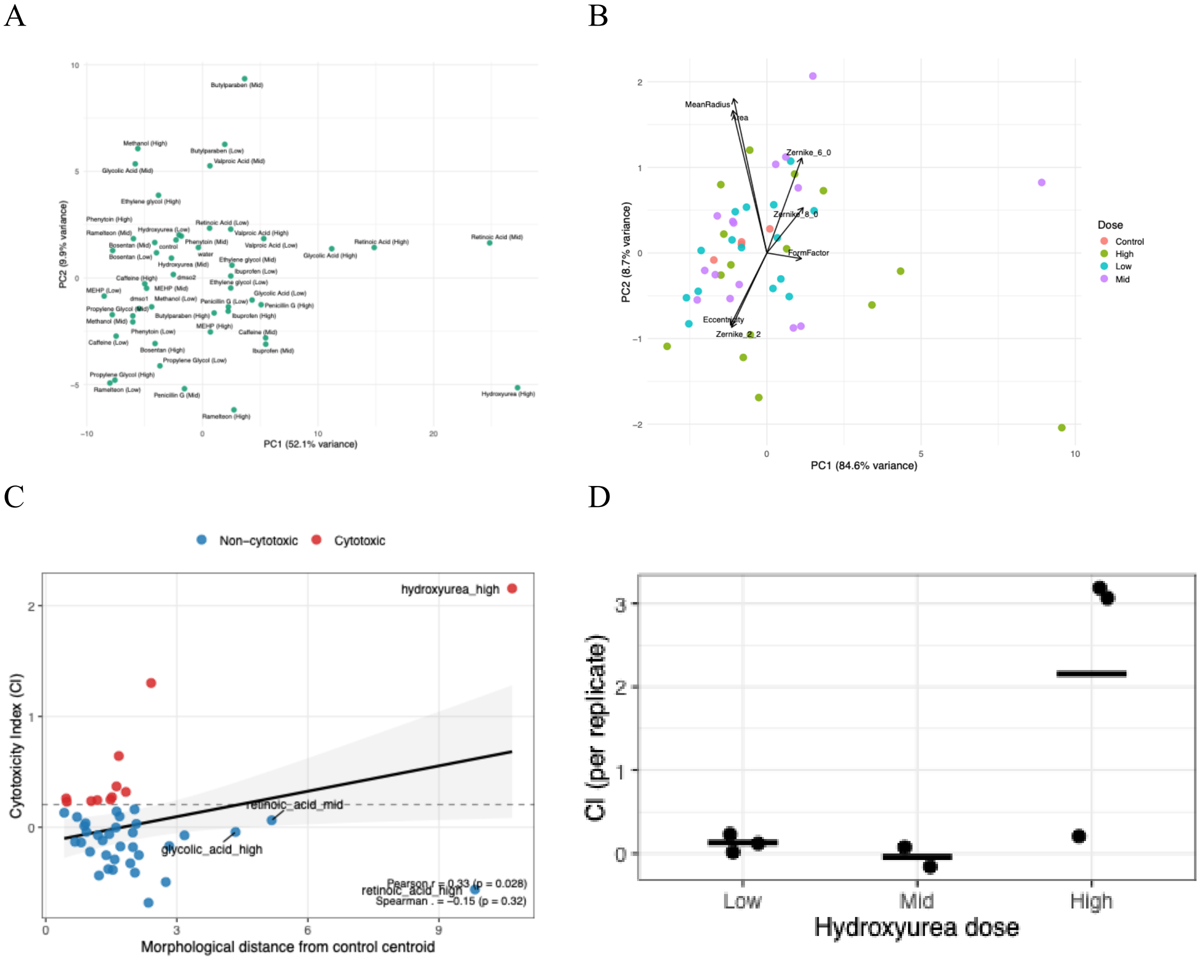


**Supplementary Figure 3. Morphological structure of compound-induced phenotypes. A.** Principal Component Analysis (PCA) of all extracted morphological features across compound-dose conditions. Each point represents a compound at a defined dose, with clustering reflecting global phenotypic similarity in CellProfiler-derived feature space. **B.** PCA of seven biologically interpretable morphological features, including size-associated metrics (MeanRadius, Area), shape descriptors (Zernike_2_2, Eccentricity), and higher-order structural parameters (FormFactor, Zernike_6_0, and Zernike_8_0). Each point represents a compound–dose condition, with dose level indicated in the legend. Loading vectors denote the direction and magnitude of feature contributions to principal components, highlighting the morphological parameters driving phenotypic separation. **C.** Scatter plot of morphological magnitude against transcriptional cytotoxicity. Each point represents one compound–dose condition. The x-axis shows morphological distance from the control centroid, computed as Euclidean distance in the z-scored space of the seven selected morphological features (MeanRadius, Area, Zernike_2_2, Eccentricity, FormFactor, Zernike_6_0, Zernike_8_0). The y-axis shows the Cytotoxicity Index (CI). Points are colored by cytotoxic class. The four PC1-driver outliers (Hydroxyurea high, Retinoic Acid mid, Retinoic Acid high, Glycolic Acid high) are labeled. The black line and grey band represent the linear regression fit with its 95% confidence interval. Correlation statistics across non-control conditions are shown on the figure (Pearson $r = 0.33$, $P = 0.028$; Spearman $\rho = -0.15$, $P = 0.32$). **D.** Replicate-level CI across the hydroxyurea dose series. Each point represents one biological replicate per dose. The y-axis shows the per-replicate CI. The x-axis groups replicates by hydroxyurea dose (Low, Mid, High). Horizontal crossbars indicate the per-dose mean. At the high dose, two of three replicates clustered tightly at CI $\approx 3$, while one replicate sat near zero alongside the Low and Mid distributions. Replicate-level rank correlation across the dose series gave Spearman $\rho = 0.5$ ($P = 0.2$).

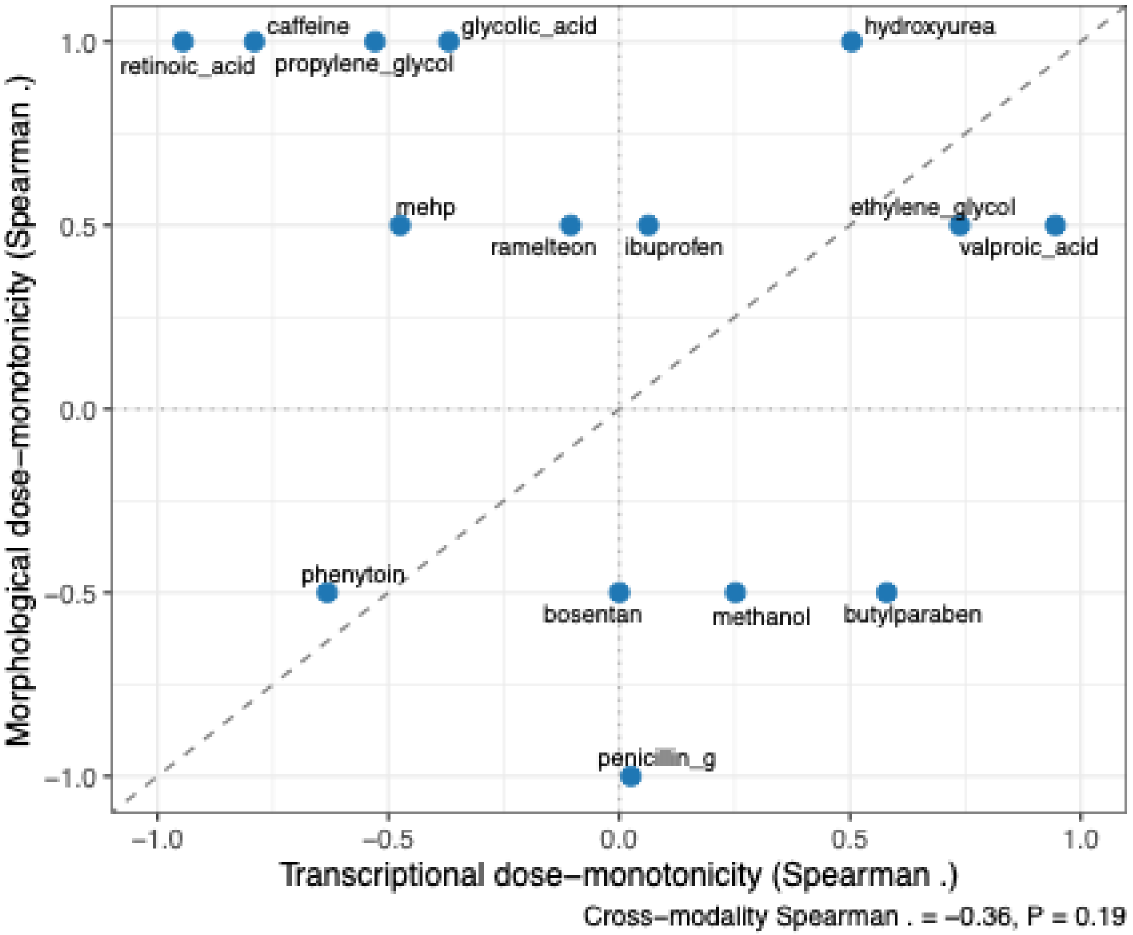


**Supplementary Figure 4**. **Cross-modality concordance of per-compound dose-monotonicity across the 15 compounds.** Each blue point represents one compound, plotted by its transcriptional dose-monotonicity score (x-axis) and its morphological dose-monotonicity score (y-axis). Both scores are per-compound Spearman rank correlations between concentration and response, computed separately from RNA and image data with treatment doses only and vehicle controls excluded. Spearman $\rho$ ranges from $-1$ to $+1$: $+1$ indicates response increasing monotonically with dose, 0 indicates no monotonic relationship, and $-1$ indicates response decreasing monotonically with dose. The numerical labels on each axis ($-1.0$, $-0.5$, 0.0, 0.5, 1.0) span this full theoretical range. Transcriptional $\rho$ uses per-replicate Cytotoxicity Index values, with two to three replicates per dose. Morphological $\rho$ uses one condition-level morphological distance per dose, restricting it to the discrete five-value scale ($-1$, $-0.5$, 0, 0.5, 1) obtainable from three ordered points. The dashed grey line marks the $y = x$ diagonal: compounds on this line have matching dose-monotonicity in both modalities, whereas off-diagonal points indicate sign disagreement or magnitude difference between transcriptional and morphological responses. Cross-modality Spearman correlation between the two per-compound $\rho$ vectors is $\rho = -0.36$ ($P = 0.19$), indicating that morphology and transcriptomics did not show statistically significant agreement in unidirectional dose-response behavior across the tested compounds.

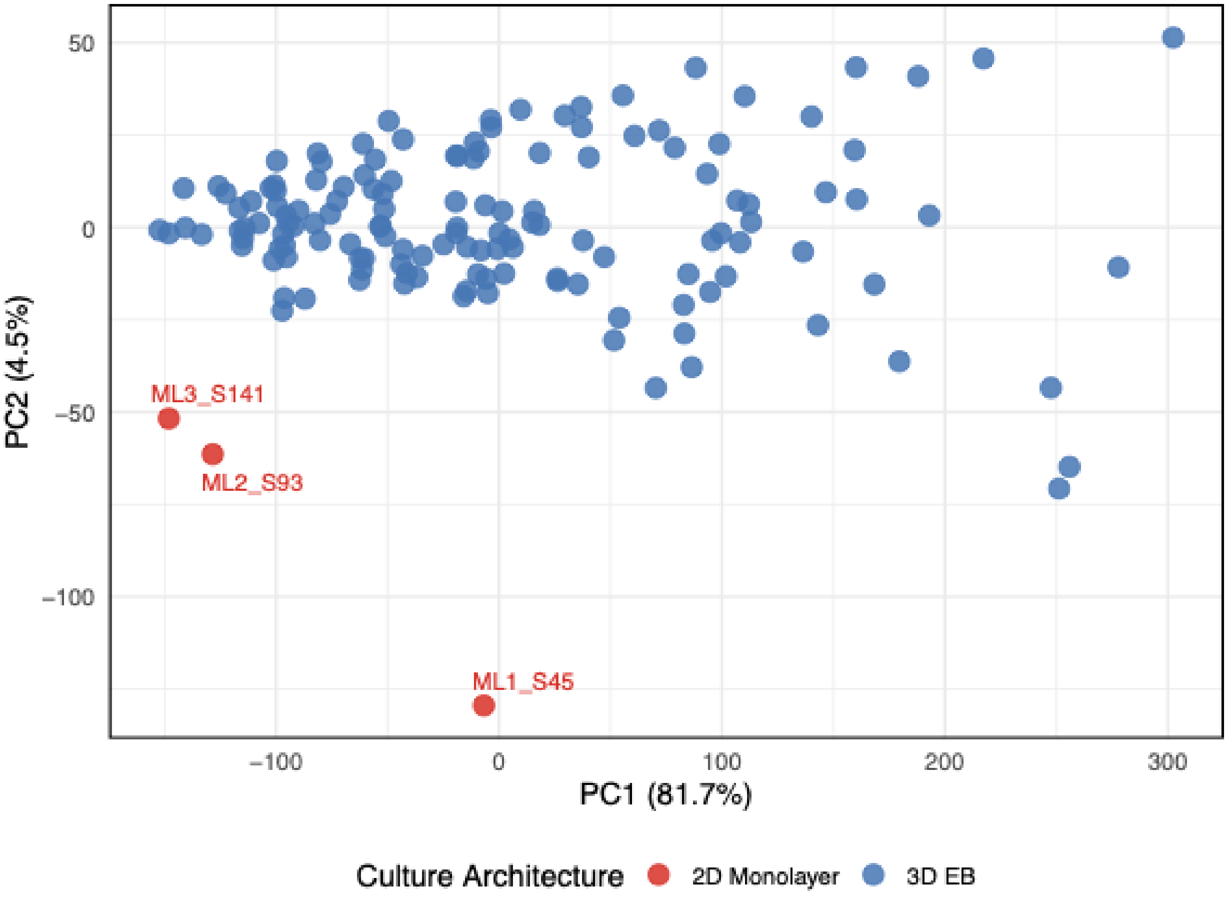


**Supplementary Figure 5. Principal component analysis of CPM-filtered RNA-seq counts separates 2D monolayer samples from 3D EB samples.** Red points indicate the three 2D monolayer samples (ML1_S45, ML2_S93 and ML3_S141), and blue points indicate the 3D EB samples spanning all compound–dose conditions. The three monolayer samples form a distinct cluster well separated from the 3D EBs.

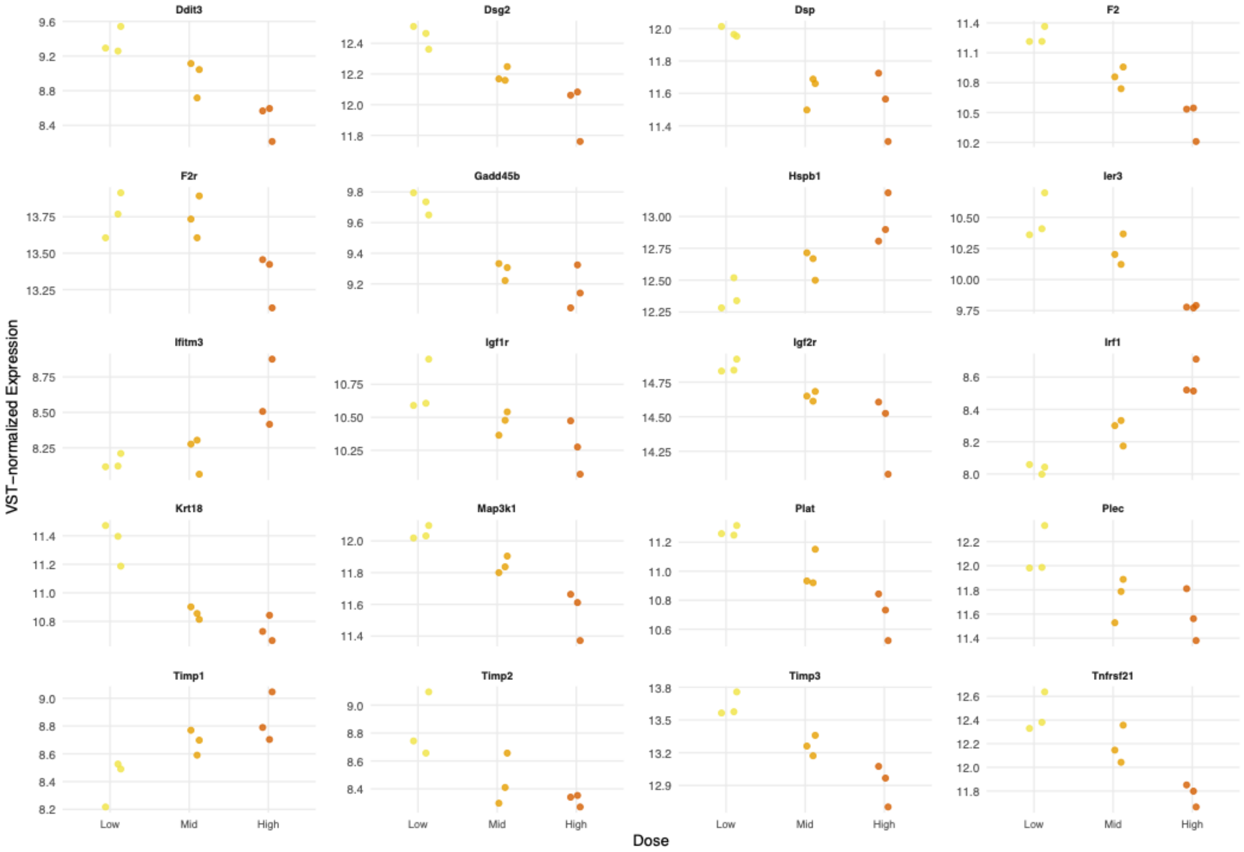


**Supplementary Figure 6. Expression of the 20 most variable apoptosis-associated genes in phenytoin-exposed EBs.** Each panel shows one gene, with expression after variance-stabilizing transformation (VST) plotted against phenytoin dose. Points represent individual biological replicates ($n = 3$ per dose), coloured from yellow (low) to dark orange (high). Genes were drawn from the merged MSigDB Hallmark, Reactome and WikiPathways apoptosis gene sets used to compute the CI.

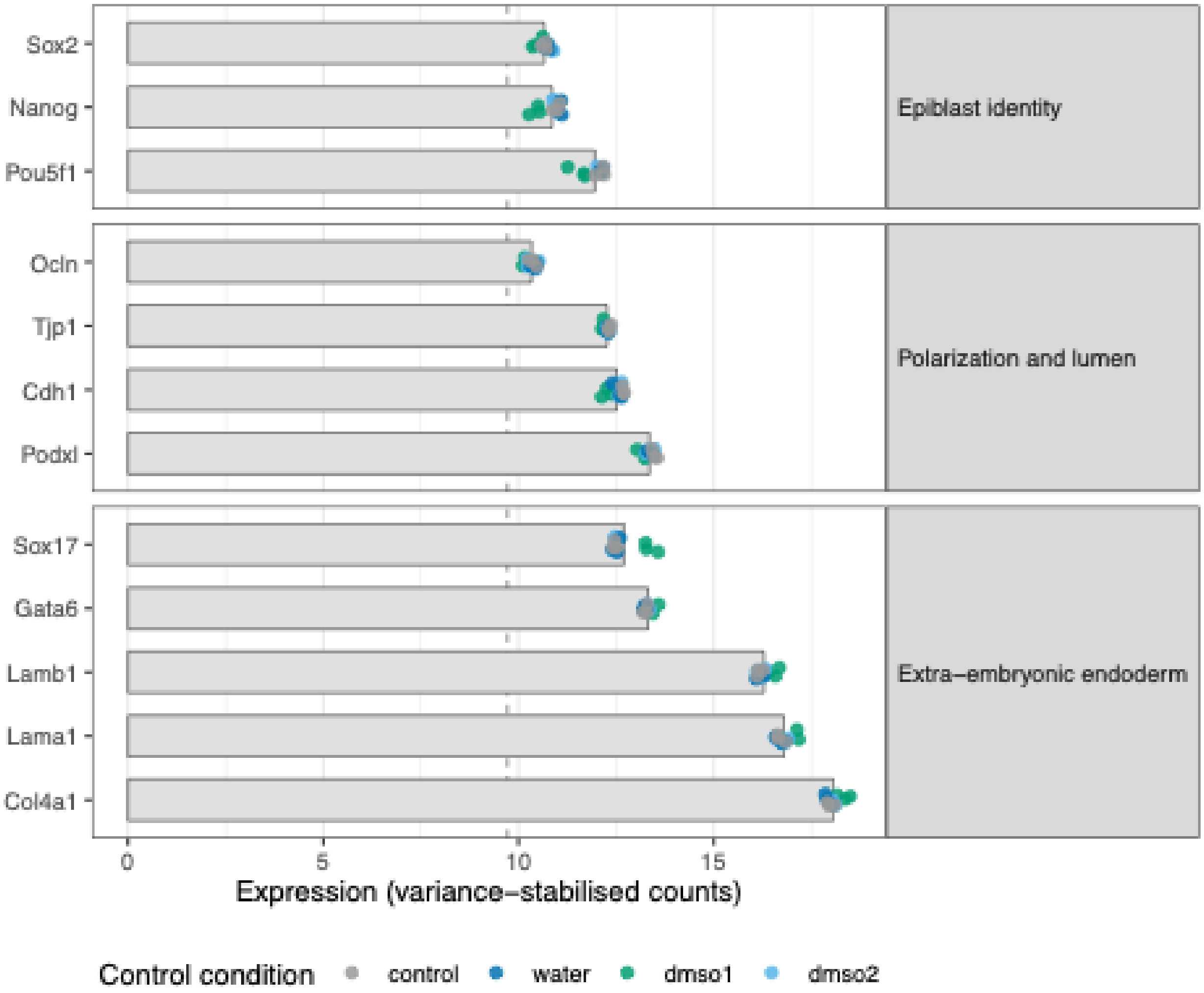


**Supplementary Figure 7. Expression of lineage and polarization markers in the control conditions.** Each bar shows mean variance-stabilized expression across all control samples, with individual samples overlaid as points colored by control condition. Markers are grouped by epiblast identity, polarization and lumen formation, and extra-embryonic endoderm. The dashed line marks the median expression of all retained genes in the same samples (9.72). Control conditions comprise the untreated, water, DMSO1 and DMSO2 arms, after removal of 2D monolayer samples and replicate outliers.
